# Exposure of passerine birds to *Borrelia burgdorferi sensu lato* in northeast France: insights from two field studies

**DOI:** 10.64898/2026.12.09.772258

**Authors:** Snour Rahimi, Julia Gonzalez, Bruno Faivre, Célia Sineau, Mathilde Lejeune, Thierry Boulinier, Sara Moutailler, Clémence Galon, Stéphanie Etienne, Younjung Kim, Laure Bournez, Raphaëlle Métras

**Affiliations:** Sorbonne Université, INSERM, Sorbonne Public Health Institute, (SPH), F75012, Paris, France; Université Bourgogne Europe, CNRS, Biogéosciences UMR 6282, 21000 Dijon, France; Centre d’Écologie Fonctionnelle et Évolutive, UMR 5175, CNRS, Université de Montpellier, IRD, EPHE, Montpellier, France; ANSES, INRAE, École Nationale Vétérinaire d’Alfort, UMR BIPAR, Laboratoire de Santé Animale, Maisons-Alfort, France; ANSES, Nancy Laboratory for Rabies and Wildlife, Malzéville, France; Department of Statistics, University of Oxford, Oxford, United Kingdom

**Keywords:** Tick-borne zoonoses, *Borrelia garinii*, *Borrelia valaisiana*, Lyme borreliosis, *Borrelia burgdorferi sensu lato*, *Turdus merula*, *Turdus philomelos*

## Abstract

Blackbirds (*Turdus merula*) and song thrushes (*Turdus philomelos*) are important tick hosts and reservoirs for *Borrelia burgdorferi sensu lato* (*Bbsl*), yet their relative contribution in local pathogen transmission remains poorly understood. We investigated their role in *Bbsl* circulation in a forest area in northeastern France by conducting two cross-sectional studies in 2023 and 2024. We collected 937 *Ixodes ricinus* ticks from 160 birds, and 117 blood samples from a subset of individuals, for pathogen and serological testing. Overall, 93% of captured birds were infested by at least one tick, with blackbirds exhibiting higher infestation levels. Among tick-infested birds, 92% (118/128) carried *Bbsl*-infected ticks, with *Borrelia garinii* (*Bg*) and *Borrelia valaisiana* (*Bv*) being the most frequently detected genospecies. A higher proportion of song thrushes than blackbirds carried *Bg*-infected larvae, whilst blackbirds carried a higher number of *Bv*-infected ticks. Anti-*Bbsl* IgG antibodies were detected in both bird species, with blackbirds over two years showing the highest proportion. Age-related patterns also differed between genospecies, with higher *Bg* prevalence in ticks feeding on young blackbirds, while the opposite pattern was observed for *Bv*. Substantial inter-individual heterogeneity was observed in the proportion of infected ticks carried by birds. Our findings highlight the complexity of *Bbsl* circulation in avian hosts and suggest that the potential contribution of blackbirds and song thrushes to pathogen transmission varies between both species according to *Bbsl*, host age and individual characteristics. Further studies are needed to disentangle the respective effects of these factors on host infection, infectiousness and pathogen transmission.

**Highlights:**

- A total of 92% of captured birds carried *Bbsl*-infected ticks.
- *B. garinii* infected more bird-attached ticks than *B. valaisiana*.
- Ticks from young blackbirds had more *B. garinii* but less *B. valaisiana* than adults.
- Age-related patterns of infected larvae differed between *Bbsl* genospecies.
- Individual birds exhibited substantial heterogeneity in *Bbsl* transmission to ticks.

## 1. Introduction

Ticks are one of the most important arthropod vectors that can transmit various pathogens to both humans and animals (Beauté et al., 2018; Boulanger et al., 2019; Rizzoli et al., 2011; Tsoumani et al., 2023). Recent data show an increase in the incidence of Lyme borreliosis (LB), the most prevalent tick-borne disease in Europe, alongside its geographical expansion (Burn et al., 2023; Davidson et al., 2025; Fu et al., 2023, 2021; Voyiatzaki et al., 2022).

In Western Europe, *Ixodes ricinus* is the most abundant tick and main vector for the *Borrelia burgdorferi* sensu lato (*Bbsl*) complex that cause LB (Kelly et al., 2025; Perez et al., 2023; Rapp et al., 2024). The circulation of these pathogens relies on complex interactions between ticks and vertebrate hosts (Kilpatrick et al., 2017; Mannelli et al., 2012). Some birds play an important role in tick-borne disease transmission dynamics, acting as hosts for the immature life stages of *I. ricinus* (Pedersen et al., 2020) as well as reservoirs for some species of *Bbsl* (James et al., 2011; Norte et al., 2013; Rataud et al., 2022; Taragel’ová et al., 2008). Particularly, birds from *Turdidae* family, such as *Turdus merula* (common blackbird) and *Turdus philomelos* (song thrushes), are considered key reservoirs for *Borrelia garinii* and *Borrelia valaisiana,* contributing greatly to the maintenance of these *Bbsl* genospecies in Europe (James et al., 2011; Robbertse et al., 2025; Taragel’ová et al., 2008) and especially in France (Rataud et al., 2022). Both genospecies have indeed been detected at higher proportions in tick larvae feeding on *Turdidae* than on other avian species (Heylen et al., 2017; Taragel’ová et al., 2008; Wolcott et al., 2021). High tick infestation levels have also been observed on both common blackbirds and song thrushes, although infestation is generally higher in blackbirds, associated with their larger body size and ground-foraging behaviour, which increases their opportunity to physically encounter ticks in low-lying vegetation (Gryczyńska and Welc-Falęciak, 2016; Marsot et al., 2012; Rataud et al., 2024). Combined with their ability to infect a high proportion of feeding ticks, this high infestation level contributes to the circulation of *Bbsl* in the environment.

*Bbsl* is transmitted through two main routes: systemic transmission, whereby an infected host infects feeding ticks or vice versa, and co-feeding transmission, whereby uninfected ticks acquire the pathogen from infected ticks feeding in close proximity, independently of host infection status (Voordouw, 2015). Vertical transmission of *Bbsl* from adult ticks (females) to their progeny (eggs, larvae) is considered to rarely occur (Gray et al., 2024; Heylen et al., 2013; Richter et al., 2012). Therefore, the infection status of larvae feeding on birds provides a relevant proxy for assessing local pathogen transmission though the host, both from systemic infection in hosts and from co-feeding infected ticks.

In this context, our study aimed first at assessing the exposure of common blackbirds (*T. merula*) and song thrushes (*T. philomelos*) to *Bbsl* (including specifically *B. garinii* and *B. valaisiana*) through the infection status of attached ticks and the serological status of the sampled birds. Secondly, we aimed at exploring the factors associated with tick *Bbsl* infection status and with birds carrying at least one infected larva, in order to discuss their potential role in local pathogen transmission in a high-risk area in France. Our analysis was conducted at two complementary scales. First, at the tick level, we explored the *Bbsl* infection status of collected ticks and their associated factors, including tick life stage and bird demographic characteristics (age, sex, tick-infestation level, species). Second, at the bird level, we assessed host exposure and infection through bird serological testing and the status of attached ticks, while specifically identifying the factors associated with birds carrying at least one infected larva, such as bird age, sex, and species, as larval infection status can reflect transmission either from the bird itself or from co-feeding infected ticks.

## 2. Materials and methods

### 2.1. Study area

Birds were caught in several parts of a peri-urban forest, Haye forest (Fôret Domaniale, 48.6779°N, 06.1001°E), near Nancy, located in Grand Est region, a high-risk area for LB and TBE (Fu et al., 2023; Mathews-Martin et al., 2025). The site, a deciduous forest, consisted mostly of *Fagus sylvatica* beech trees. Birds were caught in two separate campaigns. The first campaign took place between June 15^th^ to July 5^th^ 2023, and the second spanned May 20^th^ to June 30^th^ 2024, corresponding to the second half of the breeding season, when the bird population is mainly local.

### 2.2. Field data collection and laboratory analyses

Bird captures were carried out using mist nets (length: 18 m. and 12m., mesh: 22 and 30 mm) from about 5am to 12pm. For each captured bird, the data collection protocol (see below) was conducted soon after the capture, and the bird was released on site. Due to the lack of data on the seroprevalence of *Borrelia* in blackbirds, the birds sample size was calculated using the prevalence of *Bbsl* previously detected in engorged ticks collected from blackbirds (Rataud et al., 2022) as an indicator of the expected birds seroprevalence. Assuming an expected prevalence of 70% with a precision of 10%, the sample size was estimated at 58 birds, resulting in a target of 60 blackbirds per survey.

Once birds were captured, they were banded with aluminum rings (CRBPO, MNHN) with an individual number that we recorded, along with the official ring number (when relevant), date of capture, location of capture, bird species, sex (when possible), age class and number of attached ticks observed (Fig. 1). Because of ringing permission delay, few song thrushes captured in 2023 were not banded and were individually marked by slightly indenting the inner side of the top of the external right rectrix. Regarding age, birds were categorized as follows: juveniles less than 3 weeks old (labeled as PUL), individuals less than one year old (1A), up to one year old individuals (2A) and individuals that were more than two years old (+2A). Because in some cases we could not identify if song thrushes were 2A or +2A, then both age categories were combined into a one category (UND). For the statistical analysis (except for age class distribution by bird species), individuals aged 2A, +2A and UND were combined into a one category (+1A), resulting in two age classes: 1A and +1A. Moreover, juveniles more than 3 weeks old (labeled as PUL), were not included in the analysis.

**Figure 1.**
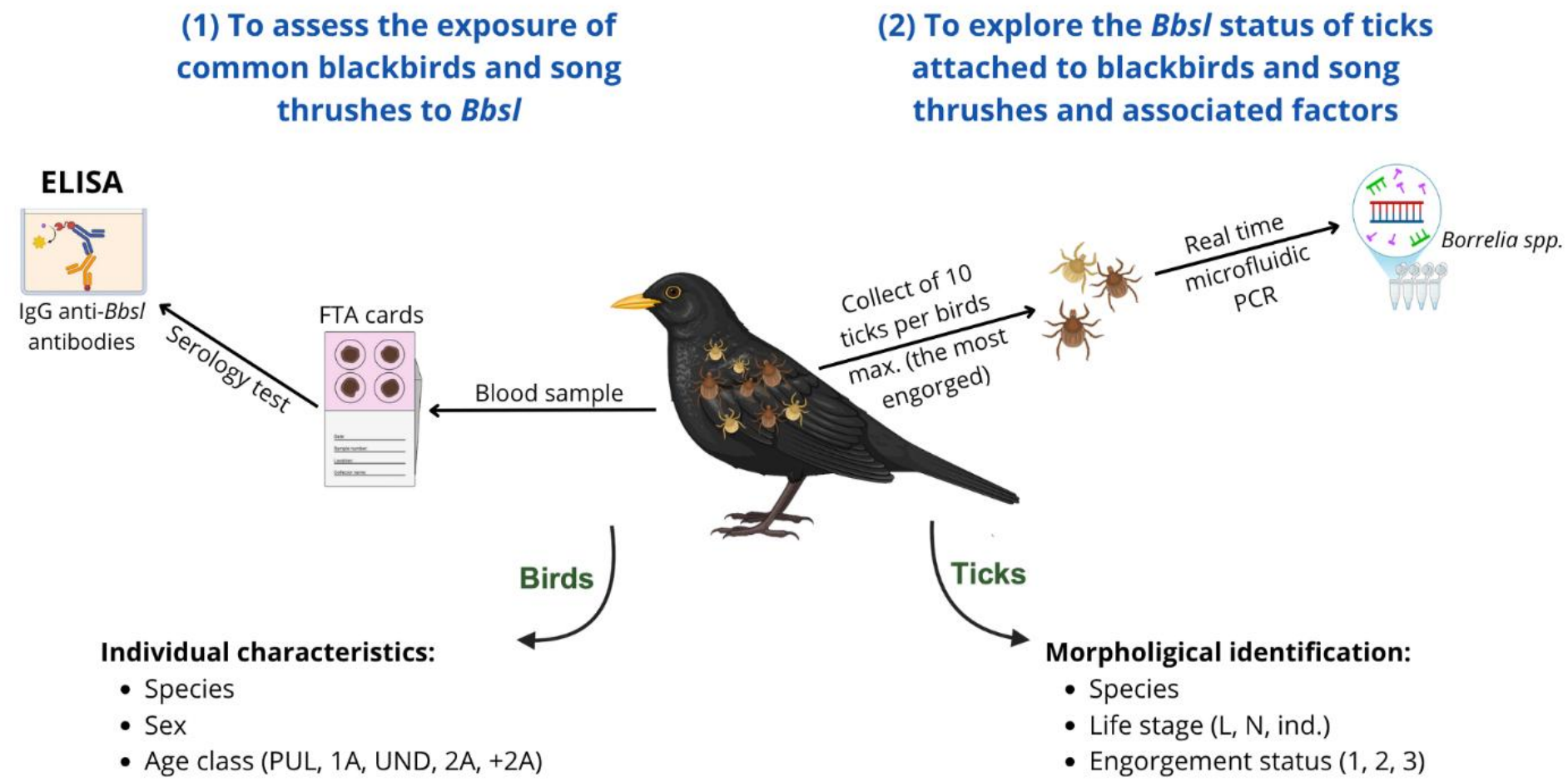
Schematic representation of data collection: example of blackbirds. Blackbirds were blood sampled in 2023 and 2024. Song thrushes were sampled only in 2024 for administrative and regulatory reasons. Blood sampled were collected using FTA cards. Then, these birds were screened by serology testing. *I. ricinus* attached were collected (10 per bird maximum) and tested by real-time PCR. Individual data were collected, such as sex, species, age class for birds, and life stage or engorgement status for ticks.

Each captured bird was checked visually for ticks, with particular attention to the head and legs, where they are most commonly observed. Overall, when birds had 10 ticks or less, we collected and tested all ticks. When birds had more than 10 ticks observed, we chose the most engorged ticks to maximize the chance to detect a microorganism if it is there (multi-pathogen screening, Fig. 1). Ticks were collected in microtubes and stored at -80°C within 7 hours following collection; however, for logistics field reasons, a subsample of ticks collected from 2024 were stored in 70% ethanol (note that the type of conservation has no influence on *Borrelia*’s DNA detection). In the laboratory, ticks were sorted by life stage and were identified up to species level using identification keys (Estrada-Peña et al., 2017; Pérez-Eid, 2007). Ticks were tested individually via multi-pathogen screening after DNA extraction, using microfluidic real-time PCR (protocol described in Moutailler and Galon, 2024) to detect *B. garinii, B.valaisiana* and *B. afzelii*. For all analyzed ticks, the tick species (*I. ricinus*) was also confirmed by real-time PCR inside the microfluidic system (ITS2 gene, (Moutailler and Galon, 2024) and only the ticks confirmed as *I. ricinus* were kept for the analysis.

Furthermore, between 300 and 400 µl of blood was drawn from the brachial vein of the caught birds using sterile 27G needles, collected into 100µl heparinized tubes, and deposited in duplicate onto FTA cards (QIAGEN, 2026) to store at room temperature for further analysis (Fig. 1). These blood samples were taken from all birds in both years, except for song thrushes in 2023 due to a delay in ethics approval. DNA extracted from blood samples were tested by the same multiple-pathogen screening used for ticks (Moutailler and Galon, 2024). In addition, serological analyses were carried out. For this, blood samples collected on FTA cards were eluted using 300 ml of a Phosphate Buffer Saline solution (PBS) before performing the Enzyme-linked Immuno Assay (ELISA) tests to detect specific IgG antibodies. Specifically, we used indirect ELISA tests to screen for anti-*Borrelia* (*Borrelia* + VlsE IgG Europe, Gold Standard Diagnostics, GmbH, Germany, sample dilution 1:101). ELISA assays were conducted according to each kit instructions and adapted to our bird samples using an anti-chicken conjugate (Anti-chicken IgY (IgG)-peroxidase antibody produced in rabbit, Sigma-Aldrich) to improve the detection of targeted antibodies. Seropositivity thresholds were re-estimated using an empirical calculation developed by (Garnier et al., 2017) (see details in Text SI Results).

### 2.3. Statistical data analysis

#### Birds and tick infestation levels

We described the characteristics of the sampled birds, with regards to species, sex, age class, tick infestation level, microorganism detected in the attached ticks and serological status, using Chi-square or Fisher’s exact tests to compare proportions between two or more groups, and Wilcoxon or Kruskal-Wallis tests to compare distributions (medians) between two or more groups respectively.

To assess the effects of bird species, age/sex class, and sampling year on the number of ticks per bird, we used a generalized linear model with a negative binomial distribution. Because the sex of some first-year individuals (1A) could not be determined, we defined a combined age-sex variable with three categories: young birds all sex combined (Young), female adults (Adult-F), and male adults (Adult-M). We used the *glm.nb* function of the *MASS* package (Ripley and Venables, 2009). The *DHARMa* package (Hartig, 2016) was used to explore patterns in the residuals using simulation-based standardized residuals.

#### At the tick-level. Bbsl infection in collected ticks and associated factors

In the epidemiological context of Europe, it is assumed that almost all circulating *Borrelia* species belong to the *Bbsl* complex (Rollins et al., 2021) or *B. miyamotoi*. Therefore, all ticks testing positive for *Borrelia spp*. were classified as *Bbsl*-positive, except those testing positive for *B. miyamotoi*. To explore the factors associated with *Bbsl*, *B. garinii* and *B. valaisiana* infections in ticks (bird species, bird age class, bird age-sex, life stage and sampling year), we fitted generalized linear mixed models (GLMM) with tick as the unit of analysis and birds’ ID as a random effect. Interactions between bird species and sampling year, and between bird species and age class, were tested. Candidate models were compared using AICc, and the most parsimonious model among those with ΔAICc < 2 was retained (Burnham and Anderson, 2004; Table S3).

#### At the bird-level: Bbsl infection in attached ticks

To assess birds’ exposure to *Bbsl*, we analyzed the proportion of birds with at least one infected ticks (larvae or nymphs) and those with positive serological results for *Bbsl* antibodies. In a second step, to assess the potential role of birds as sources of *Bbsl*, *B. garinii* and *B. valaisiana* infection for larvae through both systematic and co-feeding pathways, we analyzed the proportion of birds with at least one infected larva. Finally, to explore the variability between birds in their potential ability to harbor these pathogens, we calculated the proportion of infected ticks (or larvae) per bird (*Bbsl*, *B. garinii* and *B. valaisiana*). Since no significant difference in infection rates was found between larvae and nymphs (see section 3.2. in Results), we also ran the analyses for birds with at least three ticks (larvae and nymphs) tested, and for birds with at least 3 larvae tested, respectively. We assumed that the proportion of *Bbsl*-infected ticks (or larvae) was high if it was 70% or more, medium if it was between 40% and 70%, and low if it was less than 40%.

#### Factors associated with a bird carrying at least one larva infected with B. garinii or B. valaisiana

To identify potential associations between different categorical variables (Abdi and Valentin, 2007) we performed Multiple Correspondence Analysis (MCA), with the bird as unit of analysis. We used the MCA function of the FactoMineR package (Husson et al., 2006). The purpose was to characterize specific ecological and biological host profiles by exploring how birds’ characteristics (i.e. sex, species, sampling year, age class and tick infestation) were associated with their ticks *Bbsl* infection status. In addition, since MCA works best when there is no missing data, we only included those blackbirds and song thrushes with ticks tested by multi-pathogen screening.

We further explored the characteristics of birds carrying at least one *Bbsl*-infected larva, we fitted a multivariable logistic model. We defined a binary outcome variable as whether a bird carried at least one larva infected with *B. garinii* or *B. valaisiana* or not. Since vertical transmission of *Bbsl* rarely occurs (Richter et al., 2012; Heylen et al., 2013; Gray et al., 2024), we assumed that an infected larva acquired the pathogen either from the bird during its blood meal, or via co-feeding with other infected ticks on the same bird; both of these two processes can reflect the bird’s local epidemiological role rather than its direct infectiousness. We assessed the effect of the following explanatory variables on the outcome variable: age class by sex expressed as three categories (young birds (1A) all sex confounded, female birds of +1A years old, and male birds of +1A years old), tick infestation level (1-5 ticks, 6-10 ticks, and 11 ticks or more), sampling year and bird species. Model selection was based on the Akaike Information Criterion (AIC) value (Sanchez-Pinto et al., 2018).

## 3. Results

### 3.1. Description of caught birds and tick infestation

A total of 160 blackbirds and song thrushes (65 in 2023, and 95 in 2024, Table S1) were studied. Near 90% (88.2%, 141/160, Table S1) of these birds were above one year-old, and males were captured more frequently (68.8%, 110/160, Table S1). For blackbirds (n = 94), the most frequent age class was +2A (older than two years, 61.7%, 58/94), while for song thrushes (n = 66) 2A age class (two years old, 51.5%, 34/66) was predominant (Fisher’s exact test between the two species, *p*-value < 0.001, Fig. S1). Recapture rate was low between years since only three males from 34 captured blackbirds in 2023 were re-captured the year after.

Almost all captured blackbirds (91.1%, 86/94) and song thrushes (95.5%, 63/66) were infested by at least one tick. A total of 1,257 and 600 ticks were observed from those 86 infested blackbirds and 63 infested song thrushes, respectively. Overall, half of tick-infested birds carried between 1 to 10 ticks (Fig. S2), whereas more than 40% had 11 ticks or more. The median number of observed ticks per bird was 10 overall, and was higher for blackbirds compared to song thrushes (10 and 7 respectively, Wilcoxon test, *p*-value = 0.0174, Fig. S3A), with the highest median number of ticks per bird in the youngest age group (1A), estimated at 15 ticks (Kruskal-Wallis test, df = 3, *p*-value = 0.0135, Fig. S3B).

The results of the multivariable analysis, using a negative binomial generalized linear model, showed that the best model explaining the variation in the number of observed ticks per bird included bird species (Likelihood-ratio test (LRT), Chi², *p*-value = 0.007), and age-sex class (LRT, Chi², *p*-value = 0.035). More specifically, the model estimated that tick infestation was significantly higher in blackbirds than in song thrushes (reference group) (β = −0.39 ± 0.14 SE, *p*-value = 0.005, Fig. S4A), and adult females carried significantly more ticks than adult males (reference group) (β = 0.34 ± 0.17 SE, *p*-value = 0.043, Fig. S4B), while younger birds (1A) tended to carry more ticks than adult males (reference group), although this difference did not reach statistical significance (β = 0.42 ± 0.22 SE, *p*-value = 0.053, Fig. S4B).

### 3.2. At the tick level: Bbsl infection in collected ticks and factors associated

From the 1,857 observed ticks (on both bird species) we collected, morphologically examined and tested by multi-pathogen screening, a total of 937 *I. ricinus* ticks (305 larvae and 632 nymphs) (Tables S1 and S2). Whilst nymphs were collected from almost all captured birds (99.2%, 127/128), larvae were found on 76.6% (98/128) of birds, more specifically on 77.9% (60/77) of blackbirds and 74.5% (38/51) of song thrushes.

*Borrelia* spp. were detected in 72.5% (679/937, 95% CI [69.5-75.3]) of ticks, with *Borrelia garinii* being the most frequently identified species present in 39.6% (371/937, 95% CI [36.4-42.8]) of collected ticks (Table S2). Other *Bbsl* species detected were *B. valaisiana* (14.8% of ticks (139/937); 95% CI [12.6-17.3]), and *B. afzelii* (0.9% (8/937); 95% CI [0.37-1.7]). Overall, 158 (16.9%) ticks tested positive for non-specific *Borrelia* species, were negative for the primers targeting the different *Bbsl* species (i.e. *B. burgdorferi* sensu stricto, *B. garinii*, *B. afzelii*, *B. valaisiana*, *B. spielmanii*, *Borrelia lusitaniae*, *Borrelia bissetti*). Of these, 10 isolates were analyzed by sequencing and were identified as *B. turdi*. We also detected *Borrelia miyamotoi* in 2.8% (26/937) of the collected ticks. Therefore, assuming that *Borrelia*-positive samples belonged to the *Bbsl* complex except those positive for *B. miyamotoi*, 71.4% (669/937, 95%CI [68.4-74.3]) of the tested ticks were positive for species of the *Bbsl* complex.

According to the results of the GLMM looking at tick infected status (Table 1), bird species, bird age class and their interaction were the main factors associated with infection and the retained models differed between microorganisms (Table S3). For *Bbsl*, the retained model was a bird species and age class interaction (OR = 21.22, 95% CI [2.42-185.75], *p*-value = 0.0058, Table 1). Ticks from young blackbirds were more likely to be infected by *Bbsl* than those from adult blackbirds (94.7% vs 67.3% respectively, *p*-value < 0.001, Table S4), whereas no difference between age classes was observed in song thrushes (68.8% vs 73.7%, *p*-value = 0.437, Table S4). For *B. garinii*, the retained model included a bird species and age class interaction (OR = 20.7, 95% CI [3.15-136.02], *p*-value = 0.0016) and sampling year. In young blackbirds, ticks were more infected by *B. garinii* than in adult blackbirds (84% vs 26.5%, *p*-value < 0.001, Table S4) but no significant differences in song thrushes (59.4% vs. 48.5%, *p*-value = 0.127, Table S4). Moreover, *B. garinii* infection was higher in 2024 than in 2023 (OR = 2.14, 95% CI [1.07-4.25], *p*-value = 0.0308, Table 1). Among adults, ticks from blackbirds were less likely to be *B. garinii*-infected than those from song thrushes (OR = 0.26, 95% CI [0.13-0.52], *p*-value < 0.001, Table 1). Finally, for *B. valaisiana,* the retained model included bird species and age class without interaction. Ticks from blackbirds were more likely to be infected than those from song thrushes (OR = 2.22, 95% CI [1.08-4.56], *p*-value = 0.0293 Table 1), and ticks from young birds were less likely to be infected than those from adults (OR = 0.21, 95% CI [0.07-0.68], *p*-value = 0.0092, Table 1). More specifically, ticks from young blackbirds were less infected by *B. valaisiana* than those from adult blackbirds (5.3% vs 19.4%, *p*-valu = 0.002, Table S4), and ticks from adult song thrushes tended to be more infected than those from young song thrushes (11.3% vs 3.1%, *p*-value = 0.058, Table S4).

**Table 1.** Results of generalized linear mixed model looking at infected ticks on birds. Effects of bird species (fixed variable) and proportion of variance explained (random effects and R^2^) for the probability for ticks of being positive for *Bbsl*, *B. garinii* and *B. valaisiana*.

|  | **Probability for a tick of being positive for *Bbsl*** |  | **Probability for a tick of being positive for *B. garinii*** |  | **Probability for a tick of being positive for *B. valaisiana*** |  |
| **Variables** | **OR [95%CI]** | ***p*-value** | **OR [95%CI]** | ***p*-value** | **OR [95%CI]** | ***p*-value** |
|---|---|---|---|---|---|---|
| Bird species (baseline = *T. philomelos*) | 0.69<br>[0.33-1.42] | 0.3110 | 0.26<br>[0.13-0.52] | < 0.001 | 2.22<br>[1.08-4.56] | 0.0293 |
| Age class (baseline = *adult +1A*) | 0.88<br>[0.22-3.52] | 0.8518 | 2.63<br>[0.68-10.14] | 0.1590 | 0.21<br>[0.07-0.68] | 0.0092 |
| Bird species * age class | 21.22<br>[2.42-185.75] | 0.0058 | 20.70<br>[3.15-136.02] | 0.0016 | - | - |
| Year (baseline = 2023) | - | - | 2.14<br>[1.07-4.25] | 0.0308 | - | - |
| **Random Effects** |  |  |  |  |  |  |
| Variance (SE) | 2.17 (1.472) |  | 1.99 (1.4112) |  | 1.63 (1.2782) |  |
| Marginal R<sup>2</sup> | 0.099 |  | 0.213 |  | 0.091 |  |
| Conditional R<sup>2</sup> | 0.457 |  | 0.510 |  | 0.392 |  |
| Retained model | Bird species * age class |  | Bird species * age class + year |  | Bird species + age class |  |

Accordingly, the proportion of ticks infected with *B. garinii* (both larvae and nymphs) was higher in song thrushes than in blackbirds (50.6% vs. 33.6%, Table S2) whereas *B. valaisiana* was detected more frequently in ticks from blackbirds than from song thrushes (17.6% vs. 9.7%, Table S2). The only very few ticks infected by *B. afzelii* were nymphs (Table S2).

### 3.3. At the bird-level: Bbsl infection in attached ticks and bird serological testing

#### Proportion of birds carrying infected ticks

Ninety-two percent (92.2%) of tick-infested birds (118/128) had ticks infected by *Bbsl* (Figure 2, Table S5), with 73.4% (94/128) of birds carrying *B. garinii*-infected ticks and 47.7% (61/128) of birds carrying *B. valaisiana*-infected ticks. In addition, a higher proportion of birds carried at least one *Bbsl*-infected nymph than at least one *Bbsl*-infected larva (92.9% vs 76.5%), with no difference between bird species (Table S5). The proportion of birds carrying at least one *B. valaisiana*-infected tick was higher in blackbirds than in song thrushes (59.7% vs 29.4%), whereas it was similar for *B. garinii* (70.1% vs 78.4%) and *Bbsl* (93.5% vs 90.2%, Fig. S5). Considering larvae only, a higher proportion of song thrushes than blackbirds carried at least one *B. garinii*-infected larva (78.9% vs 45.0%), while the difference for *B. valaisiana* was weaker (36.7% vs 18.4%, Fig. S5). Furthermore, the observed number of infected ticks per bird did not differ significantly between blackbirds and song thrushes for *Bbsl* or for *B. garinii* (Fig. S5), but was higher in blackbirds for *B. valaisiana* (*p*-value = 0.002, Fig. S5).

**Figure 2.**
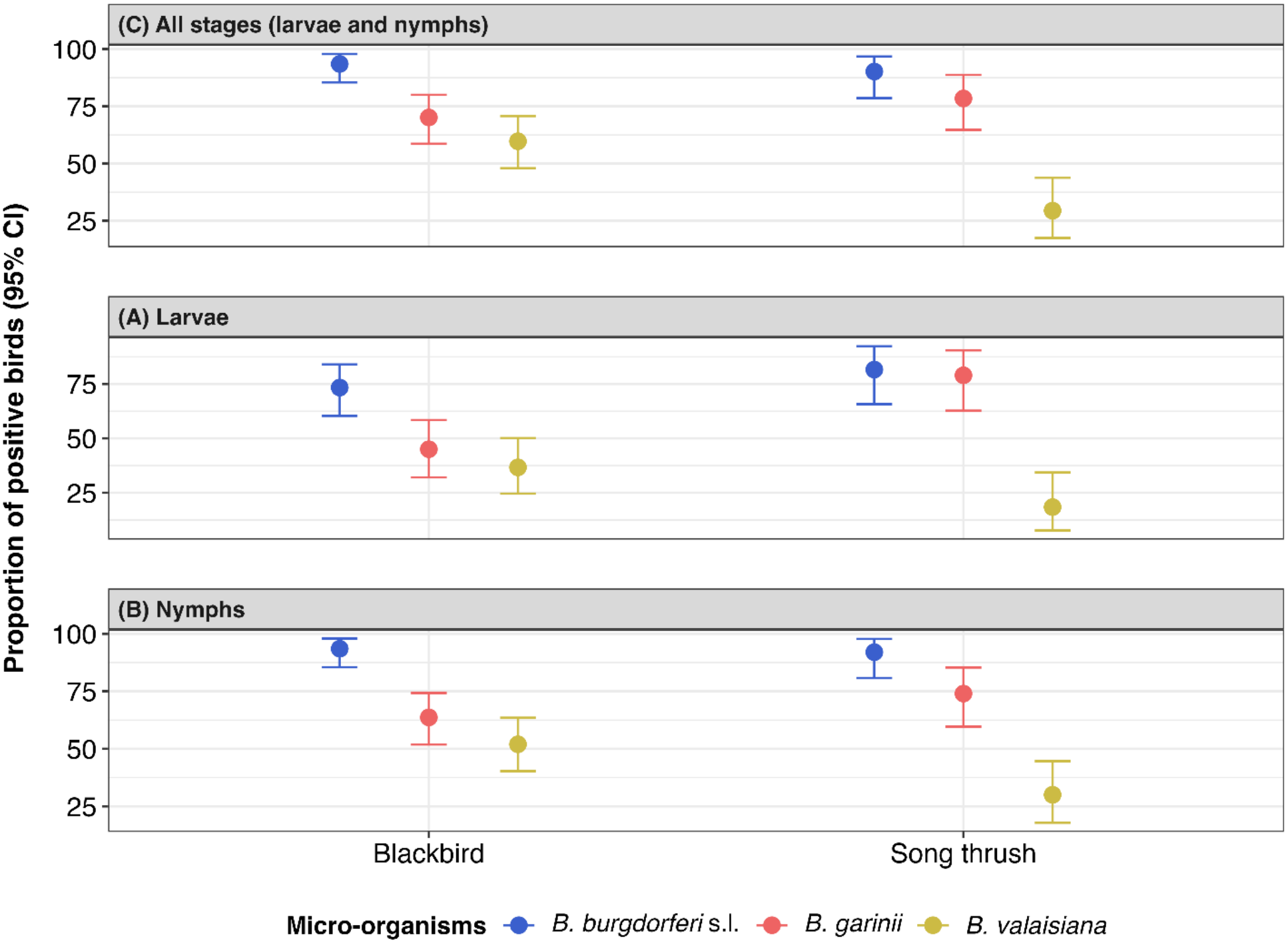
Proportion of birds carrying *Bbsl*, *B. garinii* and *B. valaisiana* infected ticks (all life stages), infected larvae and infected nymphs. Proportions and 95% CI are depicted for both species.

#### Proportion of birds carrying at least 3 infected ticks/larvae

Within-individual variation in the proportion of infected ticks per bird was assessed among birds carrying infected ticks using two subsets: one comprising 112 birds with at least three ticks tested and another comprising 53 birds with at least three larvae tested. For *Bbsl*, 63.4% (71/112) and 62.3% (33/53) of birds in these subsets, respectively, had a high proportion of *Bbsl*-infected ticks or larvae (at least 70% of *Bbsl*-positive ticks or larvae) whereas only 14.3-18.9% exhibited a lower proportion (less than 40% of *Bbsl*-positive ticks or larvae) (Table S6). For *B. garinii*, birds were distributed across the three infection levels, with about half at the low level (50.9-49.1%), 28.6-22.6% at the medium level, and 20.5-28.3% at the high level (Table S6). In contrast, for *B. valaisiana*, only 1.8–7.5% of birds had a high proportion of infected ticks or larvae, while the majority, 86.6% and 84.9%, respectively, showed low infection levels. For *Bbsl* (*B. garinii* and *B. valaisiana*), there was no marked difference between bird species. In addition, Fisher’s exact tests revealed no significant association between the level of larvae infection (low, medium, high) and the bird species, sex or the infestation level, separately in *Bbsl, B. garinii* and *B. valaisiana* (Table S7). Moreover, for *Bbsl* and *B. valaisiana*, no association was observed with age class. However, bird age class was associated with *B. garinii*-infected larvae level (Fisher’s exact test, *p*-value = 0.0012), with younger bird being more likely to be highly infectious than older birds (1A: 53.8% vs +1A: 20.0%, Table S7), and less often at the low level (7.7% vs 62.5%). For more details on infected ticks at the bird level, see SI Results (Fig. S6).

#### Proportion of bird positive to serological assay

Regarding serological testing in blood sampled birds, IgG anti-*Bbsl* antibodies were detected in both species and in both years (Figure S7, Table S8). More specifically, the proportion of birds with IgG *Bbsl* antibodies detected was estimated at 38.2% (13/34, 95% CI [22.2-56.4]) in 2023 and 19.3% (16/83, 95% CI [11.4-29.4]) in 2024 (Fig. S7). Blackbirds over two years old showed the highest proportion of IgG *Bbsl* antibodies (36.8% (21/57); 95% CI [25.5-49.8]) compared to other age classes, whilst for song thrushes, the average proportion of positive was similar across age groups (Table S8). Overall, no significant differences were observed between species in terms of the proportion of IgG *Bbsl* antibodies (25.3% vs. 23.1%).

### 3.4. Factors associated with a bird carrying at least one larva infected with B. garinii or B. valaisiana

To explore the characteristics of the sampled birds exposed to *B. garinii and/or B. valaisiana* (the most frequent *Borrelia bsl*. found in our caught birds), we performed MCA with data from 98 blackbirds and song thrushes, with the bird as an epidemiological unit. Our results showed that the modalities “Birds of one year old, all sex confounded” (young), “Birds with no larvae *B. garinii* infected”, “Birds with at least one larvae *B. garinii* infected” and “*Turdus philomelos* species” contributed more than 63% to Dimension 1 (20.85%), which explained the highest variance in the sample (Fig. S8A). As for Dimension 2 (17.35%) “Female birds aged over one year old”, “Infestation level with 11 ticks or more”, “*Turdus philomelos* species” and “Infestation level with 6-10 ticks” contributed most to its construction (more than 63%, Fig. S8A). The representation of individuals according to these two axes (Dim1 and Dim2) is presented in Fig. 3A-F. Blackbirds (Fig. 3D, “T. merula”) tended to be associated with the absence of *B. garinii-*infected larvae (Fig. 3B, “larvae_gar_0”). In contrast, song thrushes (Fig. 3D, “*T. philomelos*”) appear to be associated with young birds (Fig. 3E, “young”) and the presence of larvae infected with *B. garinii* (Fig. 3B, “larvae_gar_1”). Furthermore, adult females and males (Fig. 3E) tend to be associated with the presence of larvae infected with *B. valaisiana* (Fig. 3C) unlike younger birds. Finally, adult males tended to be associated with low and moderate infestation levels (Fig. 3A, “1-5”, “6-10”), unlike adult females, who are more often associated with high infestation levels.

**Figure 3.**
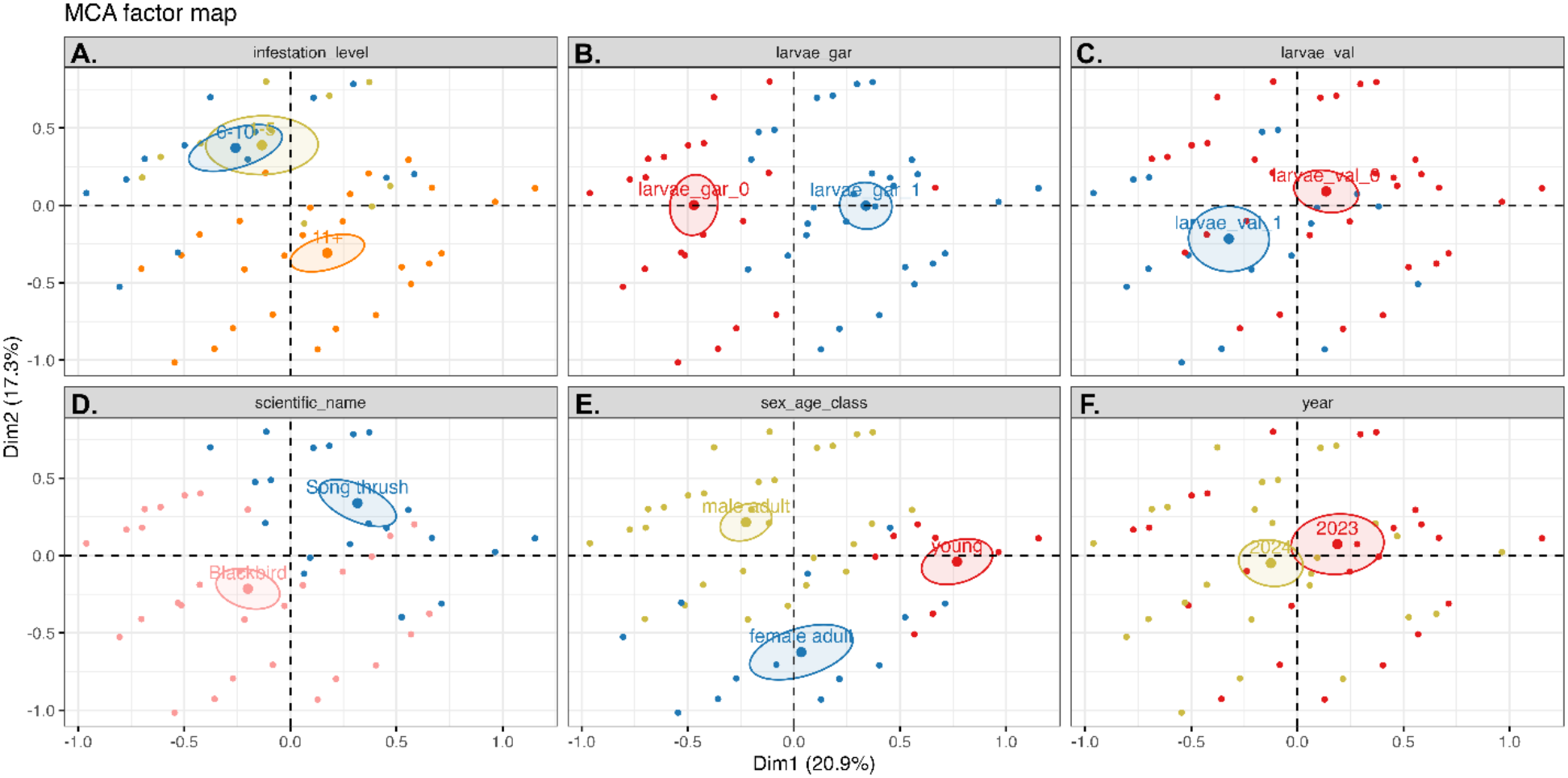
Factor map of the Multiple Correspondence Analysis: representation of individuals according to the two axes (Dim1 and Dim2) for each categorical variable: (A) tick infestation level, (B) the status of *B. garinii-*infected larvae, (C) the status of *B. valaisiana-*infected larvae, (D) bird species, (E) age and sex, (F) year of data collection. The variable “sex_age_class” has three modalities: “young” for birds of one year old all sex confounded, “female adult” for female birds over one year old and “male adult” for male birds over one year old.

Furthermore, we assessed the effect of the explanatory variables: age class by sex, tick infestation level, sampling year and bird species on the status of a bird having at least one *B. garinii* or *B. valaisiana-*infected larva (outcome variable) using a logistic regression. The results of the univariable analysis are presented in Table S9. The best multivariable model (model 3, Table 2), identified that being a young bird was a significant predictor for carrying infected larvae (*B. garinii* or *B. valaisiana*) compared to male adult (OR = 10.0, 95% CI [1.23-81.1]). Nevertheless, female adults (OR = 3.8, 95% CI [0.98-14.5]) showed higher odds of carrying infected larva, although this association was not statistically significant (*p*-value = 0.0544, Table 1).

**Table 2.** Results of multivariable logistic regression looking at birds with at least *B. garinii or B. valaisiana*-infected larvae status (positive (1)/negative (0)) as outcome variable, and age class (by sex), tick infestation level, species and year as explanatory variables.

| **Multivariable analysis** |  |  |  |
| **Variable** | **OR [95% CI]** | **p-value** | **AIC** |
|---|---|---|---|
| **Multivariable model 1** |  |  | 114.9 |
| **Age class by sex** |  |  |  |
| Male adult (baseline) | Baseline |  |  |
| Female adult (+1A female) | 2.99 [0.74-12.0] | 0.1234 |  |
| Young(1A) | 10.4 [1.2-89.7] | 0.0327 |  |
| **Tick infestation level** |  |  |  |
| 1-5 ticks (baseline) | Baseline |  |  |
| 6-10 ticks | 2.0 [0.5-8.1] | 0.3115 |  |
| 11 ticks or more | 3.0 [0.78-11.6] | 0.1083 |  |
| **Species** |  |  |  |
| Song thrushes (baseline) | Baseline |  |  |
| Blackbirds | 0.44 [0.15-1.25] | 0.1237 |  |
| **Year of collection** |  |  |  |
| Year 2023 (baseline) | Baseline |  |  |
| Year 2024 | 0.98 [0.36-2.7] | 0.9703 |  |
| **Multivariable model 2** |  |  | 112.9 |
| **Age class by sex** |  |  |  |
| Male adult (baseline) | Baseline |  |  |
| Female adult (+1A female) | 2.98 [0.74-12.0] | 0.1237 |  |
| Young (1A) | 10.4 [1.2-89.6] | 0.0324 |  |
| **Tick infestation level** |  |  |  |
| 1-5 ticks (baseline) | Baseline |  |  |
| 6-10 ticks | 2.0 [0.5-7.9] | 0.3069 |  |
| 11 ticks or more | 3.0 [0.79-11.5] | 0.1071 |  |
| **Species** |  |  |  |
| Song thrushes (baseline) | Baseline |  |  |
| Blackbirds | 0.44 [0.15-1.2] | 0.1221 |  |
| **Multivariable model 3** |  |  | 111.5 |
| **Age class by sex** |  |  |  |
| Male adult (baseline) | Baseline |  |  |
| Female adult (+1A female) | 3.8 [0.98-14.5] | 0.0544 |  |
| Young (1A) | 10.0 [1.23-81.1] | 0.0313 |  |
| **Species** |  |  |  |
| Song thrushes (baseline) | Baseline |  |  |
| Blackbirds | 0.51 [0.19-1.4] | 0.1863 |  |

Note: Young (1A) category includes all animals of one-year old, regardless their sex status.

## 4. Discussion

This study aimed to investigate the exposure of blackbirds and song thrushes to *Bbsl* in a high-risk area of northeastern France, and to assess the influence of intrinsic host characteristics (species, age and sex) on *Bbsl* circulation. To this end, we explored two complementary scales: at the tick level, by exploring the factors associated with *Bbsl* infection status in collected ticks; and at the bird level, by assessing host exposure through serology testing and identifying the factors associated with birds carrying at least one infected larva, in order to discuss their potential role in local pathogen transmission. Our study was conducted at a single locality during the breeding season, when the bird population is predominantly local and *I. ricinus* activity was at its peak. These conditions likely resulted in relatively comparable conditions of exposure to ticks and infected ticks among sampled individuals. This study design therefore provided an opportunity to investigate the contribution of host-related factors to *Bbsl* circulation under relatively consistent ecological conditions. Such studies still remain scarce (Dubska et al., 2009; Heylen et al., 2017; Michalik et al., 2008; Taragel’ová et al., 2008).

In our study, the presence of *Bbsl*-infected larvae was used as an indicator of *Bbsl* acquisition from either infected bird through systemic transmission or infected ticks through co-feeding transmission. *Bbsl* transmission via co-feeding is not anecdotal as models including co-feeding transmission explained the data more significantly than models that did not (Kim et al., 2026). Nevertheless, it cannot be excluded that these infected ticks had a previous incomplete meal on another bird or resulted from vertical transmission which may occur for some specific strain, such as *B. valaisiana* (Grigoryeva et al., 2025).

In line with other studies carried out in European countries (Dubska et al., 2009; James et al., 2011; Gryczyńska and Welc-Falęciak, 2016; Rataud et al., 2022; Heylen et al., 2017; Taragel’ová et al., 2008; Lommano et al., 2014), we observed that blackbirds and song thrushes were highly infested by *I. ricinus,* with more than 90% of individuals carrying ticks (91.1% and 95.5% respectively). However, tick infestation intensity differed between the two species, blackbirds harbouring more ticks than song thrushes (median of 10 vs 7 ticks per bird, respectively). This pattern is consistent with observations reported in most previous studies, including those conducted during the spring breeding season (Ciebiera et al., 2019; Dubska et al., 2011, 2009; Kocianová et al., 2017; Morozov et al., 2022; Taragel’ová et al., 2008) and along autumn migration routes (Lommano et al., 2014; Wilhelmsson et al., 2020). We also found that age-sex class was associated with tick infestation intensity. In fact, adult females carried significantly more ticks than adult males, whereas young birds (1A, all sex confounded) tended to carry more ticks than adult males without reaching significance, despite the highest median number of ticks in this age class. This pattern in young birds is consistent with previous studies assessing this effect at the bird community level, in which tick infestation was largely driven by Turdidae (Rataud et al., 2022; Šujanová et al., 2022; Zwick et al., 2026). It has been hypothesized that younger individuals of ground-foraging species such as blackbirds and song thrushes are more exposed to ticks due to their ecology and behavior (Zwick et al., 2026), since ground foraging increases the likelihood of encountering questing ticks in low-lying vegetation (Loss et al., 2016). It has also been suggested that their less developed immune systems could lead to higher tick infestation levels (Šujanová et al., 2022), consistent with experimental evidence showing that ticks preferentially infest younger birds with lower immune system effectiveness (Heylen and Matthysen, 2011). Additionally, one may hypothesize that the lower tick infestation observed in older birds partly reflects a progressive counter-selection of the most susceptible individuals: birds with low resistance, more heavily parasitized during their first year of life, may have lower survival rates, such that the adult population is enriched in individuals with greater tick resistance (Sol et al., 2003). However, the age-related effect pattern may not be consistent among bird species, with some studies reporting no effect of age (great tits, Rollins et al., 2021), while others have found that age effects may differ between sexes (great tits, (Heylen et al., 2013). Regarding the sex effect on tick burden among adult birds, our results are inconsistent with previous studies in blackbirds, finding higher tick burden in blackbird males (Ciebiera et al., 2019) or no significant difference of tick burden between males and females in blackbirds (Gregoire et al., 2002) or at bird community level during the breeding season in which tick burden is mainly driven by Turdidae (Marsot et al., 2012; Rataud et al., 2024). These contrasting results, obtained in different seasons and ecological contexts, suggest that sex-related differences in tick infestation may vary depending on bird species and on the behavioral ecology of birds at the time of sampling. In our study, the higher tick burden in females could be explained by the fact that Turdidae females spend significantly more time foraging on the ground than males, who spend more time monitoring their territory from above (Post and Götmark, 2006). These results should however be interpreted with caution given the limited sample size of our study.

We found that more than 90% of tick-infested birds carried at least one *Bbsl*-infected tick, indicating a high exposure of this microorganism. We observed a higher proportion of birds carrying at least one *Bbsl*-infected nymph than at least one *Bbsl*-infected larva, and interestingly no difference in the prevalence of *B. garinii* or *B. valaisiana* by tick life stages. This could reflect the previous larval blood meal of nymphs, but also the larger number of nymphs tested and the fact that fewer birds carried larvae, as a bird has a higher chance of carrying at least one infected tick when it carries more ticks. The absence of difference between tick stages for *B. garinii* and *B. valaisiana* could suggest that, given the high tick infestation and infection levels in our study area, each feeding event provides substantial opportunities for pathogen acquisition. Therefore, this could indicate that the infection status of the current avian host, together with local co-feeding opportunities, plays a major role in determining the prevalence of infected ticks, potentially reducing the relative importance of previous blood meals (Kim et al., 2026).

Overall, 71.4% of the tested ticks were infected by *Bbsl*. Birds from the Turdidae family, especially blackbirds and song thrushes are known reservoir hosts for *Bbsl*, particularly for *B. garinii* and *B. valaisiana*. These two genospecies differ in their clinical and ecological significance. *B. garinii* is one of the most common causative agents of human Lyme borreliosis in Europe and is primarily associated with neurological manifestations, whilst *B. valaisiana* has not yet been detected in human cases (Bózsik et al., 2026; Levin et al., 2026), although both are considered the main avian genospecies associated with *Bbsl* infection (Tracy and Baumgarth, 2017). Depending on the specific *Borrelia* species screened in each study, these two genospecies are among the tick-borne pathogens most frequently detected when screening *I. ricinus* ticks from passerine birds (Taragel’ová et al., 2008; Dubska et al., 2011; Gryczyńska and Welc-Falęciak, 2016; Lommano et al., 2014; Šujanová et al., 2022; Rataud et al., 2022; Kulisz et al., 2024; Capligina et al., 2014). The overall proportion of ticks infected with *B. garinii* (39.6%) was substantially higher than that infected with *B. valaisiana* (14.8%), in line with observations reported in ticks from passerine birds (Heylen et al., 2017; Kipp et al., 2006; Taragel’ová et al., 2008), although the opposite pattern was also observed in some areas (Dubska et al., 2011; Poupon et al., 2006). These differences suggest that the prevalence of these two genospecies may vary depending on the geographical location, the bird community composition and the sampling method. In addition, a substantial proportion of ticks (16.9%) tested positive for *Borrelia spp.* but negative for the *Borrelia* species were targeted. Among the subset of these samples subjected to further testing (n=10), all were identified as *B. turdi*, a species known to circulate in Turdidae birds (Norte et al., 2013a, b) but not considered pathogenic to humans (Rudenko et al., 2011). This finding suggests that *B. turdi* may account for a large proportion of the *Borrelia*-positive ticks that could not be assigned to a specific species.

Furthermore, we detected *B. afzelii* in a few ticks (0.9% of ticks, 8/937), a genospecies maintained primarily by rodents (Hanincová et al., 2003), to which birds are likely naturally resistant (Sürth et al., 2021), and which is also associated with Lyme borreliosis. We detected *B. afzelii* only in nymphs, consistent with previous studies carried in European countries reporting low prevalence of this genospecies in bird-derived ticks, predominantly in nymphs (Dubska et al., 2011; Heylen et al., 2017; Lommano et al., 2014; Taragel’ová et al., 2008). This may be explained by the fact that nymphs previously fed during the larval stage on small rodents (the main reservoirs of B. *afzelii*) and may therefore carry this genospecies (Ferquel et al., 2006; Wolcott et al., 2021).

Blackbirds and song thrushes differed in the infection of their feeding ticks, but this difference depended on the genospecies and age class. For *B. garinii*, ticks from adult blackbirds were less often infected than those from adult song thrushes, whereas the prevalence was higher in ticks from young blackbirds. The higher overall prevalence in song thrushes therefore mainly reflects adult birds, which make up most of the blackbirds sampled, and species differences should be interpreted within age classes rather than overall. For *Bbsl*, no species difference was detected among adults. For *B. valaisiana*, ticks from blackbirds were more often infected than those from song thrushes. At the bird level, a higher proportion of song thrushes than blackbirds carried at least one *B. garinii*-infected larva, and blackbirds carried a greater burden of *B. valaisiana*-infected ticks. Our results suggest that blackbirds and song thrushes differ in their capacity to transmit these two *Bbsl* genospecies to feeding ticks in our study area, potentially through both systemic and co-feeding transmission. These findings suggest that song thrushes may contribute more substantially to the transmission to ticks of *B. garinii*, whereas blackbirds may play a greater role in the transmission of *B. valaisiana*. Such differences could reflect variation in host infection prevalence and infectiousness, potentially affecting systemic transmission, as well as differences in the efficiency of co-feeding transmission between the two bird species. Interestingly, most previous studies conducted in spring reported a contrasting pattern for *B. garinii*, with either higher or similar prevalence in ticks from blackbirds compared to song thrushes, while finding a similar pattern for *B. valaisiana* (Dubska et al., 2009; Heylen et al., 2017; Taragel’ová et al., 2008). These discrepancies suggest that the relative contribution of different Turdidae species to *Bbsl* transmission may vary among study systems, potentially depending on local ecological conditions, host population characteristics and the relative abundance of the different host species. However, their relative contribution to the production of infected nymphs in the study area will depend not only on the burden of infected ticks they carry, but also on their relative abundance in the bird community and on tick feeding success and subsequent moulting success on each host species (Rataud et al., 2024). Consequently, the observed differences in infected tick burden should not be interpreted directly as differences in the overall contribution of each bird species to the local tick population infection rate.

Birds age also influenced the infection of feeding ticks, in different ways for the two genospecies. In our study, ticks feeding on young blackbirds were more often infected by *Bbsl* and *B. garinii* than those feeding on adult blackbirds, whereas no difference between age classes was observed in song thrushes. At the bird level, being young bird was significantly associated with carrying at least one larva infected with *B. garinii* or *B. valaisiana,* compared to adult males, while adult females and birds carrying 11 ticks or more showed higher odds of carrying infected larvae although not statistically significant. This is consistent with the hypothesis that young birds, which have had less exposure to *Bbsl* and a less developed acquired immunity, may have higher spirochete burden and be more infectious to feeding ticks (Heylen and Matthysen, 2011), and with the pattern reported in blackbirds by Dubska et al. (2009). Other possible explanations include prolonged periods of infectiousness or a higher efficiency of co-feeding transmission (Kim et al., 2026), but these mechanisms remain hypothetical in the absence of direct measurements of host infection and infectiousness. The absence of an age effect in song thrushes may reflect species-specific differences in immune response (Heylen et al., 2017) or ecology, but also the small number of young birds, as shown by the wide confidence intervals of the interaction terms in the GLMM models.

In contrast to *B. garinii,* ticks from young birds were less often infected by *B. valaisiana* than those from adult birds. This was observed in blackbirds and tended to be the case in song thrushes. This opposite pattern may reflect differences in infection dynamics between the two genospecies, with *B. valaisiana* potentially persisting longer in older birds compared to *B. garinii* (Heylen et al., 2017; Taragel’ová et al., 2008). It contrasts with Dubska et al. (2009), who reported a higher prevalence of *B. valaisiana*-infected larvae on young blackbirds, which may be explained by differences in local ecological conditions, seasonal sampling or study areas. Further studies are therefore needed to determine whether age-related differences in host transmission efficiency vary between *Bbsl* genospecies and bird species, rather than reflecting a general effect of age on susceptibility of infectiousness. These findings should be interpreted cautiously given the relatively small number of young birds included in our study, which may have limited our ability to detect differences and interactions between bird age and species.

Beyond the effects of bird species and age on *Bbsl* transmission to ticks via systemic or cofeeding pathways, our results suggest substantial individual heterogeneity in transmission efficiency. When looking at the proportion of infected ticks at the individual level, the majority of birds with at least three ticks or larvae tested had a high proportion of *Bbsl*-infected ticks or larvae (over 70% of *Bbsl*-infected larvae). However, the pattern differed between genospecies. For *B. garinii*, birds were distributed across low, medium and high infection levels (with about half at the low level) suggesting heterogeneity among individuals in their ability to transmit this genospecies, which could be only partly explained by an age effect. In contrast, for *B. valaisiana*, the majority showed a low infection level, suggesting that most individual birds produce a lower number of *B. valaisiana*-infected ticks. Similar patterns were observed when considering the proportion of infected ticks across both larval and nymphal stages. This individual-level heterogeneity could indicate differences in host infectiousness, immune responses, or co-feeding dynamics among birds (Heylen et al., 2015; Kim et al., 2026; Wolcott et al., 2021). However, our analyses were limited by the small number of birds with at least three larvae tested (n = 53), which reduces statistical power to detect significant differences between groups.

The results of serological assays suggested that birds may have been exposed to *Bbsl* in both years, without evidence of between-year variation. Blackbirds over two years old had the highest proportion of IgG *Bbsl*-antibodies compared to other age classes. Studies on the seroprevalence of this pathogen in animal hosts are absent, particularly in blackbirds and song thrushes. To date, no study has examined the proportion of IgG *Bbsl-*antibodies in blackbirds and song thrushes. This higher proportion of IgG *Bbsl*-antibodies in older blackbirds could indicate an acquired immunity, compared to younger blackbirds carrying more *Bbsl*-infected ticks (Dubska et al., 2009, 2011). Moreover, these serological results should be interpreted with caution due to methodological limitations, particularly the use of FTA cards for blood storage, which are not designed for protein conservation and may therefore reduce antibody detection sensitivity (Da Cunha Santos, 2018).

## 5. Conclusion

Overall, our study highlights the complexity of *Bbsl* circulation in bird hosts and provides further insights into the potential contribution of blackbirds and song thrushes to the transmission of these pathogens to ticks. Although both species are highly exposed to *I. ricinus* and frequently carry *Bbsl*-infected ticks, our results suggest that their potential contribution to pathogen circulation differs according to the *Borrelia* genospecies considered. In our study area, song thrushes appeared to be more associated with the transmission of *B. garinii* (higher proportion of larvae-infested birds, and higher prevalence in adults), whereas blackbirds may contribute more substantially to the circulation of *B. valaisiana*. Ticks from young blackbirds were more often infected by *B. garinii* but less often by *B. valaisiana* than those from adults. Beyond these species and age-related differences, our results suggest that substantial inter-individual heterogeneity in the transmission of *Bbsl* occurred, and that some birds may contribute disproportionately to the production of infected ticks. However, these conclusions rely on the infection of attached ticks and not on direct measures of host infectiousness, and on a limited number of young birds. Further studies are therefore needed. Larger sample could better characterize inter-individual variability in transmission capacity of *Bbsl* between blackbirds and song thrushes, and confirm the role of age as a determinant of *Bbsl* transmission (Kim et al., 2026). Combining field-based tick collection with experimental xenodiagnostic approaches to assess host infectiousness, as well as longitudinal monitoring of tick feeding and moulting success are needed to quantify transmission rates and the relative contribution of different bird species. Finally, integrating data on rodent communities would help to better understand the local *Bbsl* transmission dynamics, including potential interactions between avian and rodent host communities, particularly how the relative abundance of avian versus rodent hosts shapes tick feeding patterns and the local circulation of bird-associated (*B. garinii, B. valaisiana*) versus rodent-associated (*B. afzelii*) genospecies.

## Supporting information

Supplementary Informations

## Ethics statement

Bird capture and blood sampling were conducted under license from the Centre de Recherches sur la Biologie des Populations d’Oiseaux (CRBPO, BF permit # 1073).

## Funding information

This study was carried out as part of the MoZArt project of the Agence Nationale de la Recherche JCJC, grant number ANR-22-CE35-0003, the project “Des Hommes et Des Arbres” (DHDA) supported by the French government through its program “Plan d’Investissement d’Avenir - Territoire d’Innovation”, and the Metropole du Grand Nancy (Grant No. 7434).

## Credit authorship contribution statement

**Conceptualization**: RM, LB; **Methodology**: RM, LB, TB, BF; **Formal analysis**: SR; LB, CG; **Investigation and resources**: LB, CS, BF, CG, SM, ML, SE, RM, YK; **Data curation**: SR, CG, JG; **Writing - Original Draft**: SR, RM, LB; **Writing - Review & Editing**: all co-authors; **Visualization**: SR, JG, RM, LB; **Supervision**: RM; **Project administration**: RM, LB; **Funding acquisition**: RM, LB, BF, TB.

## Declarations of competing interest

The authors declare no conflict in interest.

## Acknowledgements

We would like to thank Hirrus Association for the field data collection, Solenn Boucher, Amir ALABI, Aurélie Heckmann-Gobert, Marion Fayet.

## Data availability

The dataset described in this manuscript is available and deposited in Zenodo under the following link: https://doi.org/10.5281/zenodo.24941227.

## Notes

https://zenodo.org/records/24941228

### Competing Interest Statement

The authors have declared no competing interest.

