## Supplementary Informations for "Exposure of passerine birds to *Borrelia burgdorferi sensu lato* in northeast France: insights from two field studies"

*sharing last co-authorship

^a^Sorbonne Université, INSERM, Sorbonne Public Health Institute, (SPH), F75012, Paris, France

^b^Université Bourgogne Europe, CNRS, Biogéosciences UMR 6282, 21000 Dijon, France

^c^Centre d'Écologie Fonctionnelle et Évolutive, UMR 5175, CNRS, Université de Montpellier, IRD, EPHE, Montpellier, France

^d^ANSES, INRAE, École Nationale Vétérinaire d'Alfort, UMR BIPAR, Laboratoire de Santé Animale, Maisons-Alfort, France

^e^ANSES, Nancy Laboratory for Rabies and Wildlife, Malzéville, France

^f^Department of Statistics, University of Oxford, Oxford, United Kingdom

Corresponding author: [snour.rahimi@iplesp.upmc.fr](mailto:snour.rahimi@iplesp.upmc.fr)

**1.** **Supplementary** **Results**

***1.1.*** ***Description*** ***of*** ***caught*** ***birds*** ***and*** ***tick*** ***infestation***

**Table** **S1**. Summary table of bird captured, tick-collected and blood sampled, and tick infestation data for 2023 and 2024, for both blackbirds and song thrushes

| **Species** | **Blackbirds** | | **Song** **thrushes** | | **Total** **(both** **species)** | | |
| --- | --- | --- | --- | --- | --- | --- | --- |
| **Sampling** **year** | **2023** | **2024** | **2023** | **2024** | **2023** | **2024** | **both** **years** |
| **No.** **of** **collected** **birds*** | 34 | 60 | 31 | 35 | 65 | 95 | **160** |
| **No.** **of** **tick-infested** **birds** | 27 | 59 | 29 | 34 | 56 | 93 | **147** |
| **No.** **of** **birds** **with** **ticks** **tested** | 26 | 51 | 27 | 24 | 53 | 75 | **128** |
| **No.** **of** **blood** **sampled** **and** **serological** **tested** **birds** | 34 | 57 | 0 | 26 | 34 | 83 | **117** |
| **Sex** **M/F/ind**** | 23/11/0 | 45/15/0 | 18/6/7 | 24/10/1 | 41/17/7 | 69/25/1 | **110/42/8** |
| **Age** **class** **1A/2A/+2A/UND***** | 4/12/18/0 | 7/13/40 | 7/11/9/4 | 1/23/10/1 | 11/23/27/4 | 8/36/50/1 | **19/59/77/5** |
| **No.** **of** **observed** **ticks** | 353 | 904 | 283 | 317 | 636 | 1221 | **1857** |
| **No.** **of** **collected** **and** **tested** **ticks** **by** **multi-pathogens** **screening** **(Larvae/Nymphs)** | 189 (78/111) | 418 (105/313) | 150 (65/85) | 180 (57/123) | 339 (143/196) | 596 (162/436) | **937** **(305/632)** |

*All captured birds were blood samples except song thrushes in 2023 for delay in obtaining ethical approval

**Indetermined sex

*** The age class UND includes birds over one year-old of undetermined age (2A or +2A)

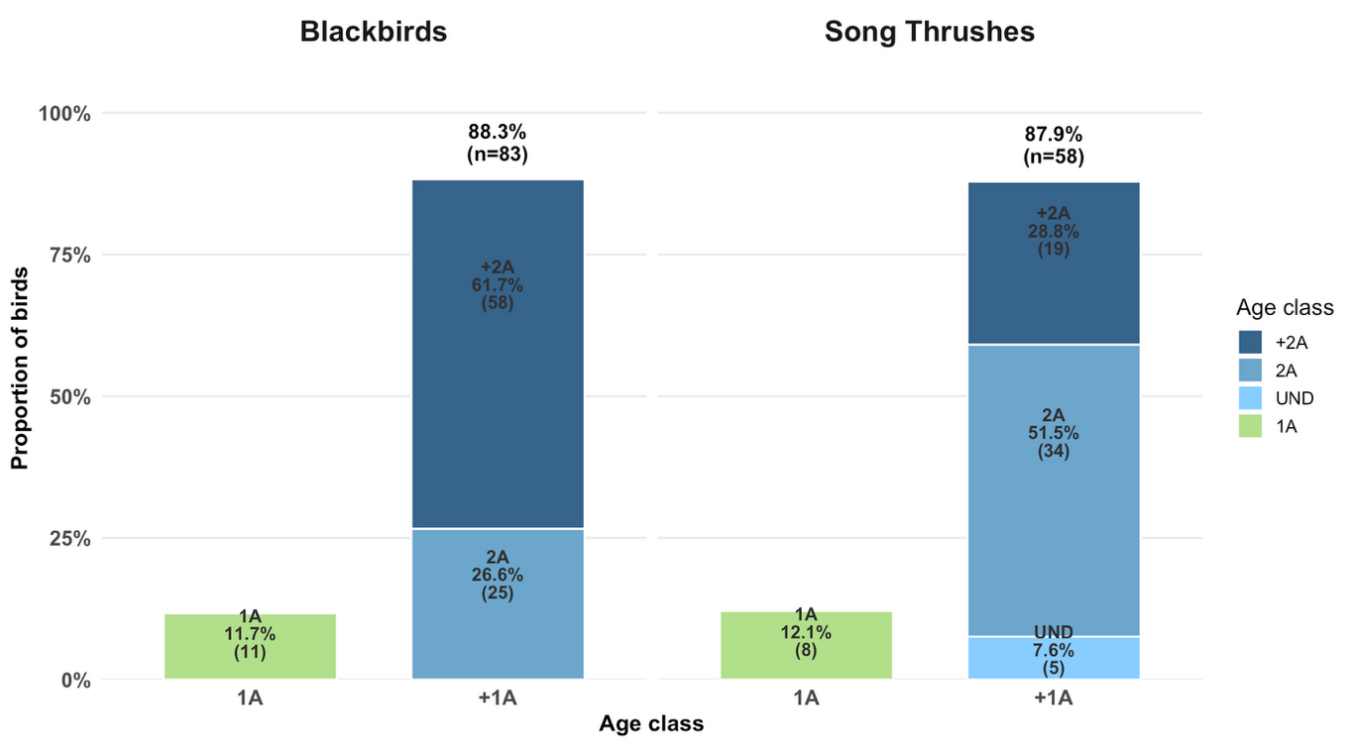

**Figure** **S1.** **Age** **class** **distribution** **by** **blackbirds** **and** **song** **thrushes** **captured**. The age class +1A includes all birds older than one year-old (that is, UND, 2A and +2A). The age class UND includes birds over one year-old of undetermined age (2A or +2A). There was no significant difference between years (Fisher’s exact, *p*-value = 0.10).

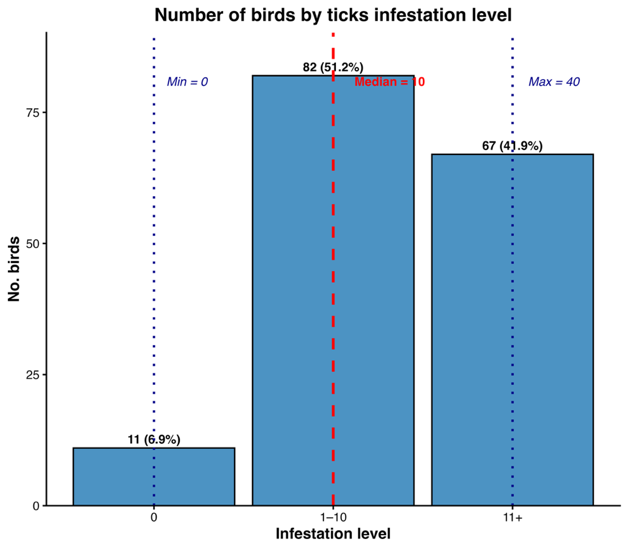

**Figure** **S2.** Number of birds by tick infestation level.

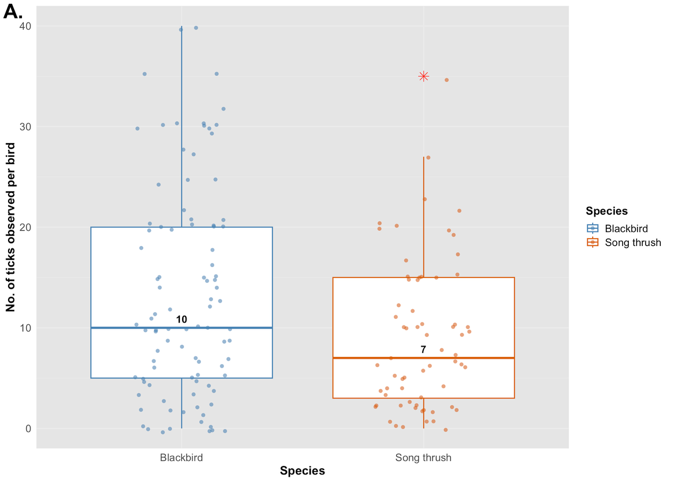

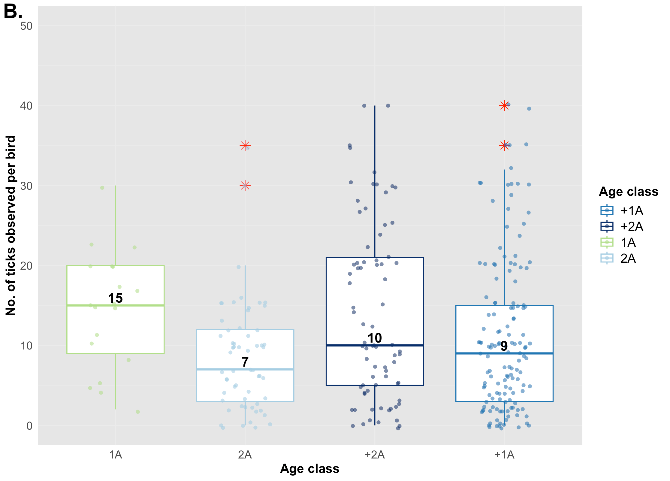

**Figure** **S3.** **Distribution** **of** **the** **number** **of** **observed** **attached** **ticks** **per** **bird** **for** **both** **years** **combined,** **(A)** **by** **species and** **(B)** **by** **age** **class.** The age class +1A includes all birds over one year old (that is, 2A and +2A).

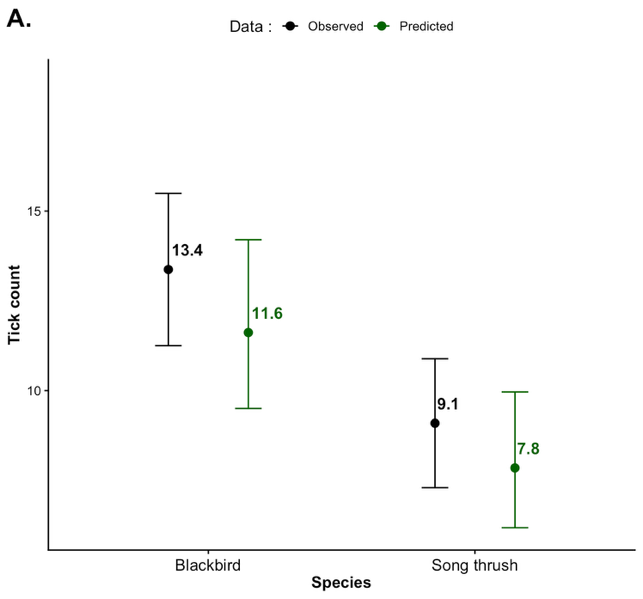

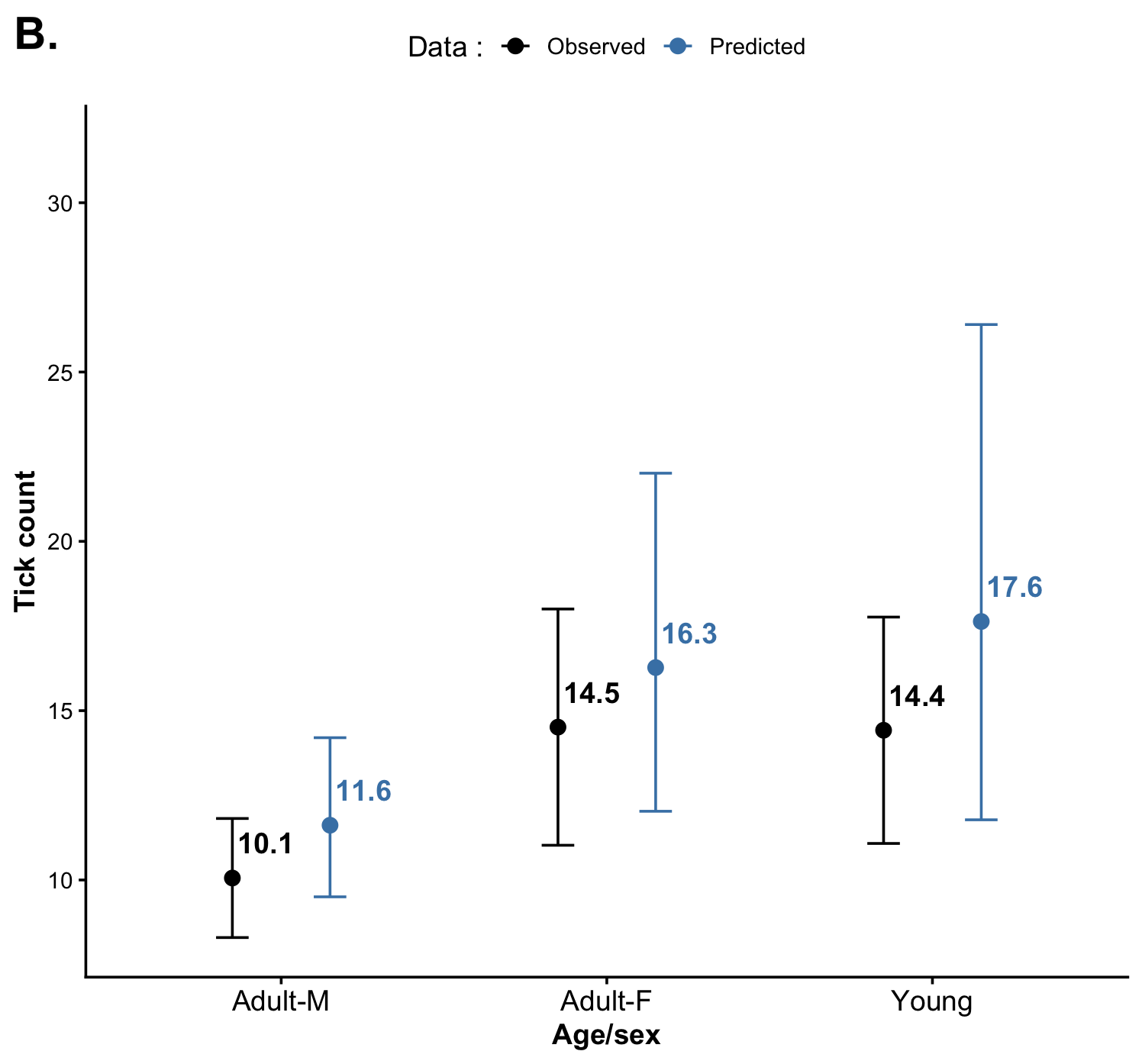

**Figure** **S4.** **Predicted** **and** **observed** **tick** **count** **per** **bird** **by** **(A)** **species** **and** **(B)** **age/sex** **from** **the** **negative** **binomial** **GLM.** Adult-M: Male birds of +1A years old. Adult-F: Female birds of +1A years old. Young**:** young birds of 1A years old, all sex confounded.

**1.2.** ***At*** ***the*** ***tick*** ***level:*** ***Bbsl*** ***infection*** ***in*** ***collected*** ***ticks,*** ***and*** ***factors*** ***associated***

**Table** **S2.** **Microorganism** **detection** **by** **life** **stage,** **in** **ticks** **attached** **to** **blackbirds** **and** **song** **thrushes**.

| **Bird** **species** | **Tick**  **stage** | **No** **of** **ticks** **tested** **N** | ***Bbsl*** | | ***B.*** ***garinii*** | | ***B.*** ***valaisiana*** | | ***B.*** ***afzelii*** | |
| --- | --- | --- | --- | --- | --- | --- | --- | --- | --- | --- |
|  |  |  | ***n*** | **%** **[95%CI]** | ***n*** | **%** **[95%CI]** | ***n*** | **%** **[95%CI]** | ***n*** | **%** **[95%CI]** |
| **Blackbirds** | **All** **stages** | 607 | 429 | 70.7%  [66.9-74.3] | 204 | 33.6%  [29.9-37.5] | 107 | 17.6%  [14.7-20.9] | 4 | 0.66%  [0.1-1.7] |
|  | **Larvae** | 183 | 122 | 66.7%  [59.3-73.4] | 64 | 35%  [28.1-42.4] | 31 | 16.9%  [11.8-23.2] | 0 | 0%  [0-2.0] |
|  | **Nymphs** | 424 | 307 | 72.4%  [67.9-76.6] | 140 | 33%  [28.6-37.7] | 76 | 17.9%  [14.4-21.9] | 4 | 0.94%  [0.26-2.4] |
| **Song** **thrushes** | **All** **stages** | 330 | 240 | 72.7%  [67.6-77.5] | 167 | 50.6%  [45.1-56.1] | 32 | 9.7%  [6.7-13.4] | 4 | 1.2%  [0.33-3.7] |
|  | **Larvae** | 122 | 92 | 75.4%  [66.8-82.8] | 71 | 58.2%  [48.9-67.1] | 12 | 9.8%  [5.2-16.6] | 0 | 0%  [0-3.0] |
|  | **Nymphs** | 208 | 148 | 71.2%  [64.5-77.2] | 96 | 46.2%  [39.2-53.2] | 20 | 9.6%  [6.0-14.5] | 4 | 1.9%  [0.52-4.9] |
| **Total** | **All** **stages** | 937 | 669 | 71.4%  [68.4-74.3] | 371 | 39.6%  [36.4-42.8] | 139 | 14.8%  [12.6-17.3] | 8 | 0.9%  [0.37-1.7] |
|  | **Larvae** | 305 | 214 | 70.2%  [64.7-75.2] | 135 | 44.3%  [38.6-50.0] | 43 | 14.1%  [10.4-18.5] | 0 | 0%  [0-1.2] |
|  | **Nymphs** | 632 | 455 | 72.0%  [68.3-75.5] | 236 | 37.3%  [33.6-41.2] | 96 | 15.2%  [12.5-18.2] | 8 | 1.3%  [0.55-2.5] |

Note: *n* represents the number of ticks among N total ticks collected and tested.

**Table** **S3.** **Comparison** **and** **selection** **of** **GLMM** **models** **predicting** **the** **presence** **of** ***Bbsl*,** ***B.*** ***garinii*** **and** ***B.*** ***valaisiana*** **in** **ticks** **collected** **from** **birds,** **based** **on** **the** **adjusted** **Akaike** **Information** **Criterion** **(AICc).** The following are indicated: degrees of freedom (DF), log-likelihood (LL), AICc, delta AICc (Δ) and Akaike Weight (W).

| **MODEL** | **DF** | **LL** | **AICc** | **Δ** | **W** |
| --- | --- | --- | --- | --- | --- |
| **Probability** **for** **a** **tick** **to** **be** **positive** **for** ***Bbsl*** |  |  |  |  |  |
| *NULL* *MODEL* | 2 | -496.276 | 996.6 | 9.76 | 0.003 |
| Bird species * age class + life stage | 6 | -487.358 | 986.8 | 0.00 | 0.339 |
| **Bird** **species** ***** **age** **class** | **5** | **-488.969** | **988.0** | **1.20** | **0.186** |
| **Probability** **for** **a** **tick** **to** **be** **positive** **for** ***B.*** ***garinii*** |  |  |  |  |  |
| NULL MODEL | 2 | -532.743 | 1069.5 | 38.86 | 1.5e-09 |
| **Bird** **species** ***** **age** **class** **+** **year** | **6** | **-509.28** | **1030.6** | **0.00** | **0.401** |
| Life-stage + bird species * year + bird species * age class | 8 | -507.724 | 1031.6 | 0.96 | 0.025 |
| **Probability** **for** **a** **tick** **to** **be** **positive** **for** ***B.*** ***valaisiana*** |  |  |  |  |  |
| NULL MODEL | 2 | -361.399 | 726.8 | 9.32 | 0.003 |
| **Bird** **species** **+** **age** **class** | **4** | **-354.724** | **717.5** | **0.00** | **0.334** |
| Bird species + age-sex | 5 | -354.646 | 719.4 | 1.86 | 0.013 |
| Bird species * age class | 5 | -354.698 | 719.5 | 1.97 | 0.125 |

Note: Only models with Δ < 2 are presented (in addition to the null models). The retained model is shown in bold.

**Table** **S4.** **Microorganism** **detection** **by** **birds’** **age** **class** **by** **sex,** **in** **ticks** **attached** **to** **young/adult** **blackbirds** **and** **song** **thrushes** (*p*-value corresponding to Fisher’s exact tests).

| **Bird** **species** | **Microorganism** | **%** **of** **infection** **in** **ticks** **attached** **to** **young** **birds** **(n/N)** **[95%** **CI]** | **%** **of** **infection** **in** **ticks** **attached** **to** **adult** **birds**  **(n/N)** **[95%** **CI]** | ***p*-value** |
| --- | --- | --- | --- | --- |
| **Blackbirds** | *Bbsl* | 94.7% (71/75)  [86.9-98.5] | 67.3% (358/532)  [63.1-71.3] | <0.001 |
|  | *B.* *garinii* | 84% (63/75)  [73.7-91.4] | 26.5% (141/532)  [22.8-30.5] | <0.001 |
|  | *B.* *valaisiana* | 5.3% (4/75)  [1.5-13.1] | 19.4% (103/532)  [16.1-23.0] | 0.002 |
| **Song** **thrushes** | *Bbsl* | 68.8% (44/64)  [55.9-79.8] | 73.7% (196/266)  [68.0-78.9] | 0.437 |
|  | *B.* *garinii* | 59.4% (38/64)  [46.4-71.5] | 48.5% (129/266)  [42.3-54.7] | 0.127 |
|  | *B.* *valaisiana* | 3.1% (2/64)  [0.4-10.8] | 11.3% (30/266)  [7.7-15.7] | 0.058 |
| **Total** | *Bbsl* | 82.7% (115/139)  [75.4-88.6] | 69.4% (554/798)  [66.1-72.6] | 0.001 |
|  | *B.* *garinii* | 72.7% (101/139)  [64.5-79.9] | 33.8% (270/798)  [30.6-37.2] | <0.001 |
|  | *B.* *valaisiana* | 4.3% (6/139)  [1.6-9.2] | 16.7% (133/798)  [14.1-19.4] | <0.001 |

Note: *n* represents the number of ticks among N total ticks collected and tested.

***1.3.*** ***At*** ***the*** ***bird-level:*** ***Bbsl*** ***infection*** ***in*** ***attached*** ***ticks*** ***and*** ***bird*** ***serological*** ***testing***

***Proportion*** ***of*** ***birds*** ***carrying*** ***infected*** ***ticks***

**Table** **S5.** **Proportion** **of** **birds** **carrying** ***Bbsl*,** ***B.*** ***garinii*** **and** ***B.*** ***valaisiana*** **infected** **ticks,** **infected** **larvae** **and** **infected** **nymphs** (denominator: tick-infested birds)

| **Bird** **species** | **Ticks** **stage** | **%** **of** **birds** **with** **ticks** ***Bbsl*-infected** **(n/N)** **[95%** **CI]** | **%** **of** **birds** **with** **ticks** ***B.*** ***garinii*** **-infected** **(n/N)** **[95%** **CI]** | **%** **of** **birds** **with** **ticks** ***B.*** ***valaisiana*** **-** **infected** **(n/N)** **[95%** **CI]** |
| --- | --- | --- | --- | --- |
| **Blackbirds** | All stages | 93.5% (72/77)  [85.5-97.9] | 70.1% (54/77)  [58.6-80.0] | 59.7% (46/77)  [47.9-70.8] |
|  | Larvae | 73.3% (44/60)  [60.3-83.9] | 45.0% (27/60)  [32.1-58.4] | 36.7% (22/60)  [24.6-50.1] |
|  | Nymphs | 93.5% (72/77)  [85.5-97.9] | 63.6% (49/77)  [51.9-74.3] | 51.9% (40/77)  [40.3-63.5] |
| **Song** **thrushes** | All stages | 90.2% (46/51)  [78.6-96.7] | 78.4% (40/51)  [64.7-88.7] | 29.4% (15/51)  [17.5-43.8] |
|  | Larvae | 81.6% (31/38)  [65.7-92.2] | 78.9% (30/38)  [62.7-90.4] | 18.4% (7/38)  [7.7-34.3] |
|  | Nymphs | 92.0% (46/50)  [80.8-97.8] | 74.0% (37/50)  [59.7-85.4] | 30.0% (15/50)  [17.9-44.6] |
| **Total*** | All stages | 92.2% (118/128)  [86.1-96.2] | 73.4% (94/128)  [64.9-80.9] | 47.7% (61/128)  [38.8-56.7] |
|  | Larvae | 76.5% (75/98)  [66.9-84.5] | 58.2% (57/98)  [47.8-68.1] | 29.6% (29/98)  [20.8-39.7] |
|  | Nymphs | 92.9% (118/127)  [87.0-96.7] | 67.7% (86/127)  [58.8-75.7] | 43.3% (55/127)  [34.5-52.4] |

*A total of 128 birds had ticks tested (51 Song thrushes and 77 blackbirds). Only 98 birds had larvae tested (38 Song thrushes and 60 blackbirds), and 127 had nymphs tested. (50 Song thrushes and 77 blackbirds).

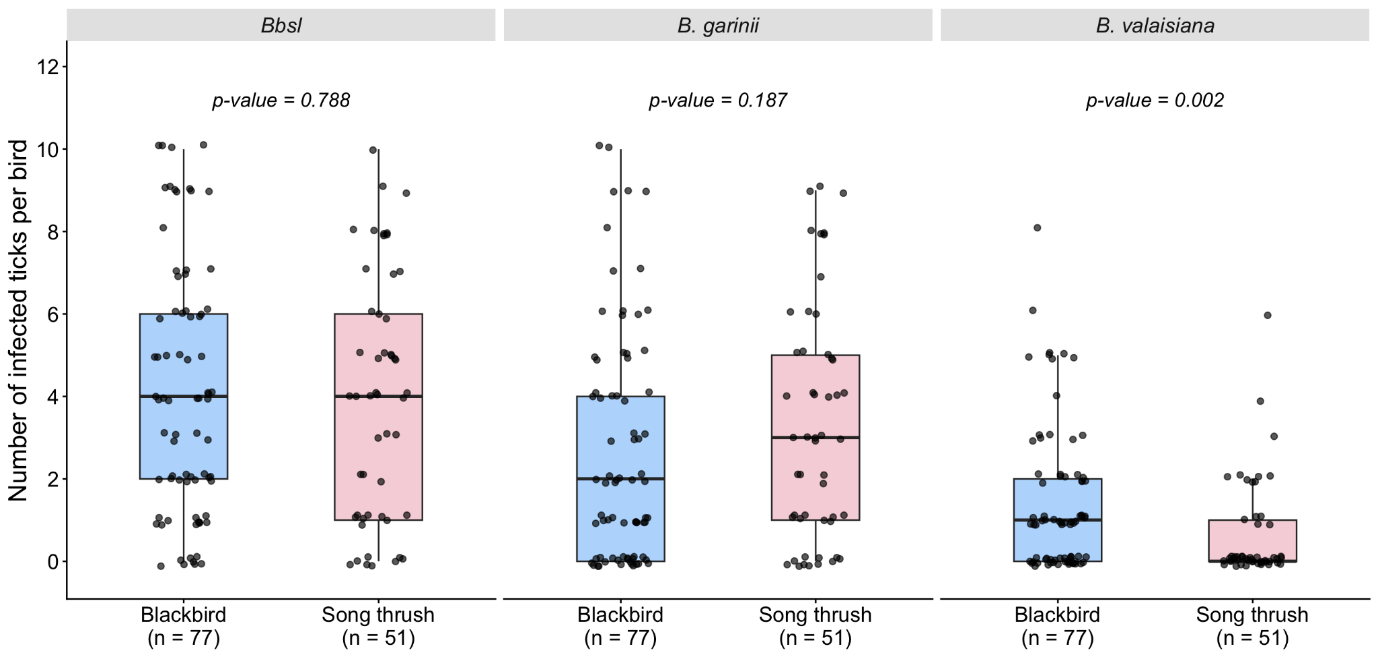

**Figure** **S5.** **Observed** **number** **of** ***Bbsl*,** ***B.*** ***garinii*** **or** ***B.*** ***valaisiana*-infected** **ticks** **per** **bird** **in** **blackbirds** **and** **song** **thrushes.** *p*-values correspond to Wilcoxon tests comparing bird species.

***Proportion*** ***of*** ***birds*** ***carrying*** ***at*** ***least*** ***3*** ***infected*** ***ticks/larvae***

**Table** **S6.** **Birds** **with** **at** **least** **3** **ticks** **tested**, split in three levels of *Borrelia* genospecies (*Bbsl*, *B.* *garinii* and *B.* *valaisiana*) infected larvae (high, medium and low)

| **Micro-organisms** | **Bird** **species** | **%** **of** **infected** **ticks** **per** **bird** | **All** **ticks** | | **Only** **Larvae** | |
| --- | --- | --- | --- | --- | --- | --- |
|  |  |  | **No.** **birds** | **%** **of** **birds** | **No.** **birds** | **%** **of** **birds** |
| ***Bbsl*** | Blackbirds | [0-40[ | 11 | 15.3 [7.9-25.7] | 7 | 21.9 [9.3-40.0] |
|  |  | [40-70[ | 18 | 25.0 [15.5-36.6] | 5 | 15.6 [5.3-32.8] |
|  |  | [70-100] | 43 | 59.7 [47.5-71.1] | 20 | 62.5 [43.7-78.9] |
|  |  | *Total* | *72* | *-* | *32* | *-* |
|  | Song thrushes | [0-40[ | 5 | 12.5 [4.2-26.8] | 3 | 14.3 [3.0-36.3] |
|  |  | [40-70[ | 7 | 17.5 [7.3-32.8] | 5 | 23.8 [8.2-47.2] |
|  |  | [70-100] | 28 | 70.0 [53.5-83.4] | 13 | 61.9 [38.4-81.9] |
|  |  | *Total* | *40* | *-* | 21 | *-* |
|  | All | [0-40[ | 16 | 14.3 [8.4-22.2] | 10 | 18.9 [9.4-32.0] |
|  |  | [40-70[ | 25 | 22.3 [15.0-31.2] | 10 | 18.9 [9.4-32.0] |
|  |  | [70-100] | 71 | 63.4 [53.8-72.3] | 33 | 62.3 [47.9-75.2] |
|  |  | *Total* | 112 | - | 53 | - |
| ***B.*** ***garinii*** | Blackbirds | [0-40[ | 43 | 59.7 [47.5-71.1] | 19 | 59.4 [40.6-76.3] |
|  |  | [40-70[ | 17 | 23.6 [14.4-35.1] | 6 | 18.8 [7.2-36.4] |
|  |  | [70-100] | 12 | 16.7 [8.9-27.3] | 7 | 21.9 [9.3-40.0] |
|  |  | *Total* | *72* | *-* | 32 | *-* |
|  | Song thrushes | [0-40[ | 14 | 35.0 [20.6-51.7] | 7 | 33.3 [14.6-57.0] |
|  |  | [40-70[ | 15 | 37.5 [22.7-54.2] | 6 | 28.6 [11.3-52.2] |
|  |  | [70-100] | 11 | 27.5 [14.6-43.9] | 8 | 38.1 [18.1-61.6] |
|  |  | *Total* | *40* | *-* | 21 | *-* |
|  | All | [0-40[ | 57 | 50.9 [41.3-60.5] | 26 | 49.1 [35.1-63.2] |
|  |  | [40-70[ | 32 | 28.6 [20.4-37.9] | 12 | 22.6 [12.3-36.2] |
|  |  | [70-100] | 23 | 20.5 [13.5-29.2] | 15 | 28.3 [16.8-42.3] |
|  |  | *Total* | 112 | - | 53 | - |
| ***B.*** ***valaisiana*** | Blackbirds | [0-40[ | 60 | 83.3 [72.7-91.1] | 27 | 84.4 [67.2-94.7] |
|  |  | [40-70[ | 11 | 15.3 [7.9-25.7] | 3 | 9.4 [2.0-25.0] |
|  |  | [70-100] | 1 | 1.4 [0.0-7.5] | 2 | 6.2 [0.8-20.8] |
|  |  | *Total* | 72 | *-* | 32 | *-* |
|  | Song thrushes | [0-40[ | 37 | 92.5 [79.6-98.4] | 18 | 85.7 [63.7-97.0] |
|  |  | [40-70[ | 2 | 5.0 [0.6-16.9] | 1 | 4.8 [0.1-23.8] |
|  |  | [70-100] | 1 | 2.5 [0.1-13.2] | 2 | 9.5 [1.2-30.4] |
|  |  | *Total* | 40 | *-* | 21 | *-* |
|  | All | [0-40[ | 97 | 86.6 [78.9-92.3] | 45 | 84.9 [72.4-93.3] |
|  |  | [40-70[ | 13 | 11.6 [6.3-19.0] | 4 | 7.5 [2.1-18.2] |
|  |  | [70-100] | 2 | 1.8 [0.2-6.3] | 4 | 7.5 [2.1-18.2] |
|  |  | *Total* | 112 | - | 53 | - |

Note: [0-40[ = low, [40-70[ = medium, [70-100] = high. The total number in each cell corresponds to the total number of birds with at least 3 larvae tested.

**Table** **S7.** **Characteristics** **of** **birds** **with** **at** **least** **3** **larvae** **tested**, split in three levels of *Bbs,* *B.garinii* or *B.* *valaisianal*-infected larvae (high, medium and low)

| **Characteristics** | | **Infection** **proportion** **in** **attached** **larvae** **HIGH:** **at** **least** **70%** | | | **Infection** **proportion** **in** **attached** **larvae** **MEDIUM:** **40-70%** | | | **Infection** **proportion** **in** **attached** **larvae** **LOW:** **less** **than** **40%** | | | **TOTAL** |
| --- | --- | --- | --- | --- | --- | --- | --- | --- | --- | --- | --- |
| **Micro-organisms** | | ***Bbsl*** | ***B.*** ***garinii*** | ***B.*** ***valaisiana*** | ***Bbsl*** | ***B.*** ***garinii*** | ***B.*** ***valaisiana*** | ***Bbsl*** | ***B.*** ***garinii*** | ***B.*** ***valaisiana*** |  |
| **Species** | **Blackbirds** | **20/32** **(62.5%)** | 7/32 (21.9%) | 2/32 (6.2%) | **5/32** **(15.6%)** | 6/32 (18.8%) | 3/32 (9.4%) | **7/32** **(21.9%)** | 19/32 (59.4%) | 27/32 (84.4%) | **32** |
|  | **Song** **thrushes** | **13/21** **(61.9%)** | 8/21 (38.1%) | 2/21 (9.5%) | **5/21** **(23.8%)** | 6/21 (28.6%) | 1/21 (4.8%) | **3/21** **(14.3%)** | 7/21 (33.3%) | 18/21 (85.7%) | **21** |
| **Age** **class** | **1A** | **9/13** **(69.2%)** | 7/13 (53.8%) | 0/13 (0.0%) | **3/13** **(23.1%)** | 5/13 (38.5%) | 0/13 (0.0%) | **1/13** **(7.7%)** | 1/13 (7.7%) | 13/13 (100.0%) | **13** |
|  | **+1A** | **24/40** **(60.0%)** | 8/40 (20.0%) | 4/40 (10.0%) | **7/40** **(17.5%)** | 7/40 (17.5%) | 4/40 (10.0%) | **9/40** **(22.5%)** | 25/40 (62.5%) | 32/40 (80.0%) | **40** |
| **Sex** | **Female** | **12/16** **(75.0%)** | 4/16 (25.0%) | 3/16 (18.8%) | **2/16** **(12.5%)** | 3/16 (18.8%) | 1/16 (6.2%) | **2/16** **(12.5%)** | 9/16 (56.2%) | 12/16 (75.0%) | **16** |
|  | **Male** | **18/30** **(60.0%)** | 8/30 (26.7%) | 1/30 (3.3%) | **5/30** **(16.7%)** | 6/30 (20.0%) | 3/30 (10.0%) | **7/30** **(23.3%)** | 16/30 (53.3%) | 26/30 (86.7%) | **30** |
|  | **Ind*** | **3/7** **(42.9%)** | 3/7 (42.9%) | 0/7 (0.0%) | **3/7** **(42.9%)** | 3/7 (42.9%) | 0/7 (0.0%) | **1/7** **(14.3%)** | 1/7 (14.3%) | 7/7 (100.0%) | **7** |
| **Tick-** | **1-5** **ticks** | **1/2** **(50.0%)** | 0/2 (0.0%) | 1/2 (50.0%) | **0/2** **(0.0%)** | 0/2 (0.0%) | 0/2 (0.0%) | **1/2** **(50.0%)** | 2/2 (100.0%) | 1/2 (50.0%) | **2** |
| **Infestation** | **6-10** **ticks** | **5/8** **(62.5%)** | 2/8 (25.0%) | 1/8 (12.5%) | **1/8** **(12.5%)** | 0/8 (0.0%) | 1/8 (12.5%) | **2/8** **(25.0%)** | 6/8 (75.0%) | 6/8 (75.0%) | **8** |
| **levels** | **Over** **11** **ticks** | **27/43** **(62.8%)** | 13/43 (30.2%) | 2/43 (4.7%) | **9/43** **(20.9%)** | 12/43 (27.9%) | 3/43 (7.0%) | **7/43** **(16.3%)** | 18/43 (41.9%) | 38/43 (88.4%) | **43** |

*Indetermined sex

Note:

For *Bbsl*: Fisher’s exact tests revealed no significant association between the level of *Bbsl-*infected larvae infection (low, medium, high) and the bird species (*p*-value = 0.673), the age class (*p*-value =0.656), the sex (*p*-value = 0.442) or the infestation level (*p*-value = 0.703).

For *B.* *garinii*: Fisher’s exact tests revealed no significant association between the level of *B.* *garinii*-infected larvae infection (low, medium, high) and the bird species (*p*-value = 0.205), the sex (*p*-value = 0.371) or the infestation level (*p*-value = 0.223). However, birds age class was associated with *B.* *garinii*-infected larvae levels (*p*-value = 0.0012).

For *B.* *valaisiana*: Fisher’s exact tests revealed no significant association between the level of *B.* *valaisiana*-infected larvae infection (low, medium, high) and the bird species (*p*-value = 1), the age class (*p*-value = 0.352), the sex (*p*-value = 0.367) or the infestation level (*p*-value = 0.118).

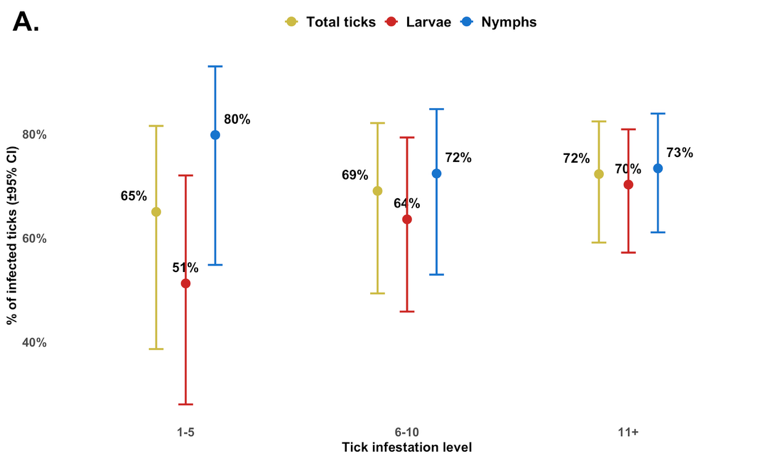

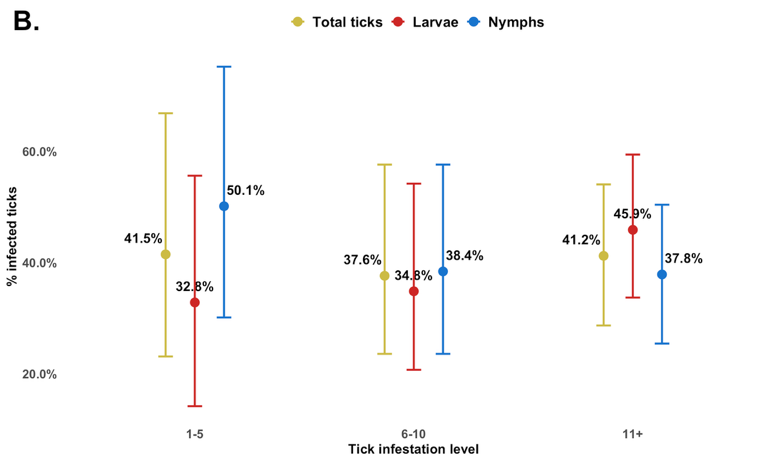

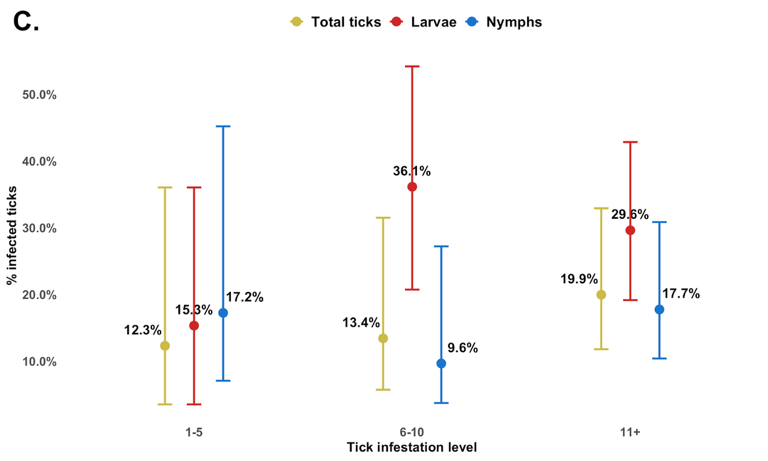

**Figure** **S6.** **Average** **proportion** **of** ***(A)*** ***Bbsl-,*** ***(B)*** ***B.*** ***garinii-*** ***and*** ***(C)*** ***B.*** ***valaisiana-*infected** **tick** **by** **tick-infestation** **level,** **and** **95%CI.** No significant difference was observed between tick-infestation level and proportion of infection, in terms of the total proportion of infected ticks (Kruskal-Wallis test, df = 2, *p*-value > 0.44 for all microorganisms), infected larvae (Kruskal-Wallis test, df = 2, *p*-value > 0.29 for all microorganisms) or infected nymphs (Kruskal-Wallis test, df = 2, *p*-value > 0.28 for all microorganisms).

Overall, the proportion of infected birds did not differ significantly according to their tick infestation levels when analyzed within each tick stage (Kruskal-Wallis tests, p-value > 0.28 for all tests; for more details, see Fig. S6): birds carrying a higher number of larvae or nymphs were not more likely to be positive for *Bbsl*, *B.* *garinii* or *B.* *valaisiana* than those with lower infestation levels.

***Proportion*** ***of*** ***birds*** ***positive*** ***to*** ***serological*** ***assay***

***Threshold*** ***estimation*** ***for*** ***bird*** ***serological*** ***status***. To determine seropositive and seronegative birds, we re-estimated threshold positivity values, and compared the fit of two statistical models fitted to ELISA test results (optical densities) as previously described (Garnier et al., 2017). A first model assumed a single normal distribution, while a second model assumed the existence of two normal distributions corresponding to seronegative and seropositive individuals. Then, the Akaike Information Criteria (AIC) was used to determine which of these two models fitted best the observed data. When the model with two distributions offered a better fit, the positivity threshold was estimated as the mean of the distribution of individuals assumed to be seronegative, plus three standard deviations. This choice is designed for a high specificity (99%), reducing the risk of false positives.

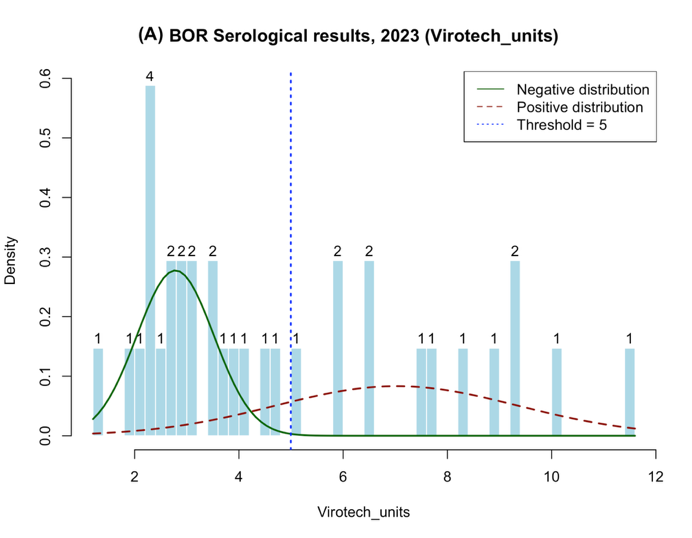

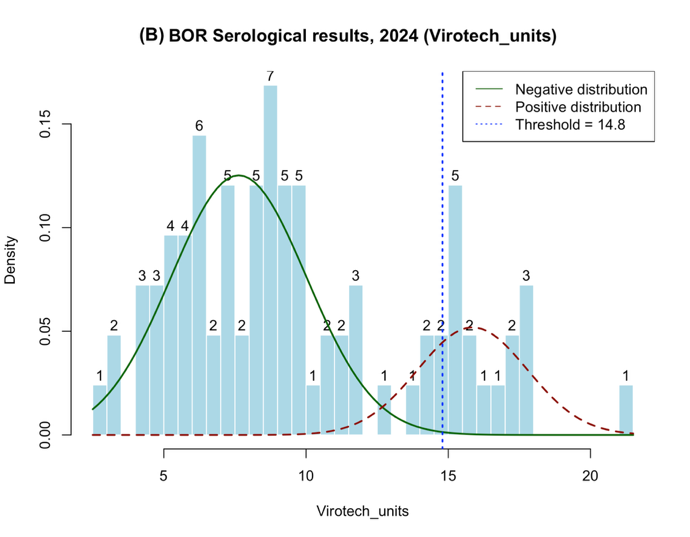

**Figure** **S7.** **Serological** **results**. Distribution of values from serological tests. *Borrelia* serological results in (A) 2023 and (B) 2024 using the indirect ELISA test. The dashed vertical blue line represents the estimated threshold value. In 2023, 38.2% (95%CI [22.2-56.4], 13/34) of sampled birds were positive. In 2024, 19.3% (95%CI [11.4-29.4], 16/83) sampled birds were positive.

**Table** **S8.** **Serological** **ELISA** **testing**: number of birds sampled and tested, and number of seropositive, by species and age class, both years confounded.

| **Bird** **species*** | **Age** **class** | **n/N**  **positives/tested** | **%** **of** **IgG** ***Bbsl*** **antibodies** **detection** **[95%CI]** |
| --- | --- | --- | --- |
| **Blackbirds** | **All** **age** **groups** | **23/91** | **25.3%** **[16.7-35.5]** |
|  | 1A | 0/11 | 0% [0-25.9] |
|  | 2A | 2/23 | 8.7% [2.4-26.8] |
|  | +2A | 21/57 | 36.8% [25.5-49.8] |
|  | **+1A**  **(incl.** **both** **2A** **and** **+2A)** | **23/80** | **28.7%** **[20-39.5]** |
| **Song** **thrushes** | **All** **age** **groups** | **6/26** | **23.1%** **[9.0-43.6]** |
|  | **1A** | 0/1 | 0% [0-79.3] |
|  | 2A | 4/17 | 23.5% [9.6-47.3] |
|  | +2A | 2/8 | 25% [7.1-59.1] |
|  | **+1A**  **(incl.** **both** **2A** **and** **+2A)** | **6/25** | **24%** **[1.5-23.4]** |

*34 blackbirds were blood sampled in 2023. 57 blackbirds and 26 song thrushes were blood sampled in 2024

***1.4.*** ***Factors*** ***associated*** ***with*** ***a*** ***bird*** ***carrying*** ***at*** ***least*** ***one*** ***larva*** ***infected*** ***with*** ***B.*** ***garinii*** ***or*** ***B.*** ***valaisiana***

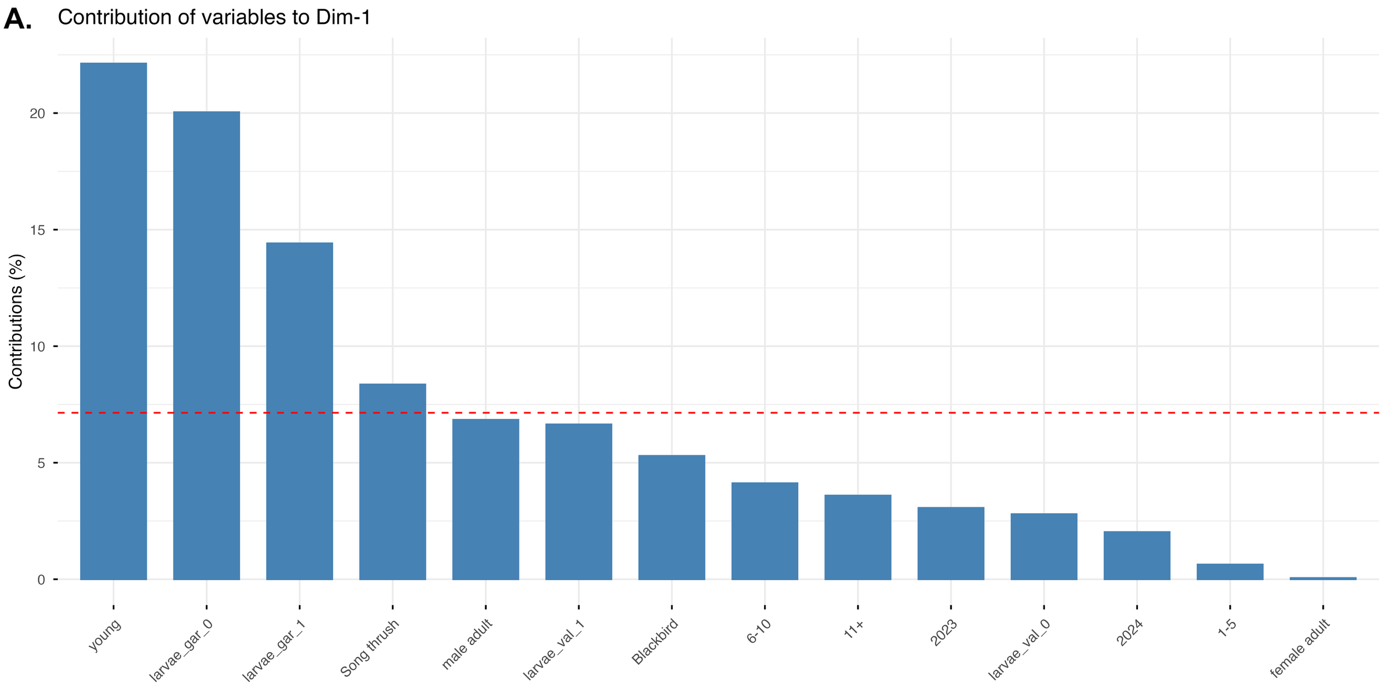

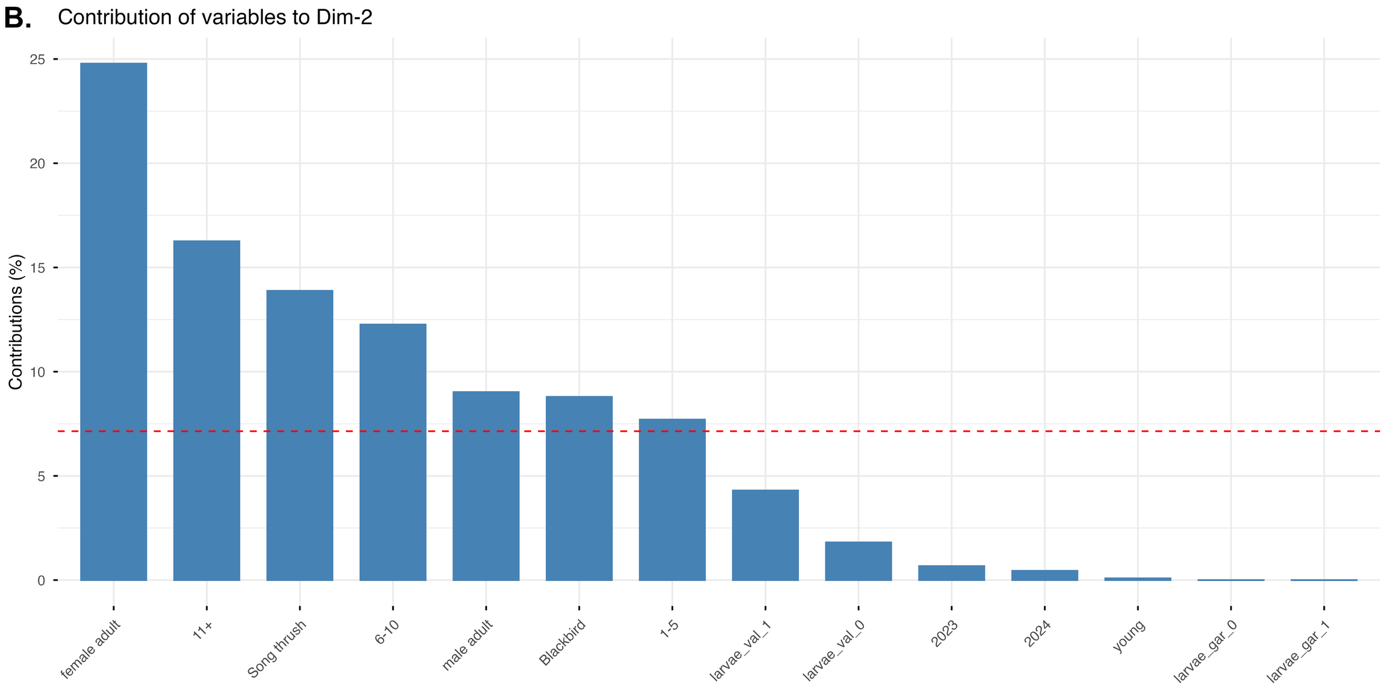

**Figure** **S8.** **Contribution** **of** **variables** **to** **(A)** **Dim-1** **and** **(B)** **Dim-2** **according** **to** **the** **different** **modalities.**

Note:

Variable age and sex

“young” = Birds of one year old, all sex confounded,

“female adult” = Female birds aged over one year old,

“male adult” = Male birds aged over one year old.

Variable infestation level

“1-5” = Infestation level with 1-5 ticks,

“6-10” = Infestation level with 6-10 ticks,

“11+” = Infestation level with 11 ticks or more.

Variable year of sampling

“2023” = Sampling year 2023,

“2024” = Sampling year 2024.

Variable birds with at least one infected larvae B. garinii

“larvae_gar _0” = Birds with no larvae *B.* *garinii* infected,

“larvae_gar_1” = Birds with at least one larvae *B.* *garinii* infected.

Variable birds with at least one infected larvae B. valaisiana

“larvae _val_0” = birds with no larvae *B.* *valaisiana* infected,

“larvae _val_1” = birds with at least one larvae *B.* *valaisiana* infected.

Variable species

“Song thrush” = *Song* *thrush* species,

“Blackbird” = *Blackbird* species.

The modalities “Birds of one year old”, “Birds with no larvae *B.* *garinii* infected”, “Birds with at least one larvae *B.* *garinii* infected” and “*Song* *thrush* species” contributed more than 63% to Dimension 1 (20.85%), which explained the highest variance in the sample. As for Dimension 2 (17.35%) “Female birds aged over one year old”, “Infestation level with 11 ticks or more”, “*Song* *thrush* species” and “Infestation level with 6-10 ticks” contributed most to its construction (more than 63%).

**Table** **S9.** **Results** **of** **the** **univariable** **logistic** **regression**, with *B.* *garinii* *or* *B.* *valaisiana*-infected larvae status (positive (1)/negative (0)) as outcome variable, and age class (by sex), tick infestation level, species, sex and year as explanatory variables.

| **Univariable** **analysis** | | | |
| --- | --- | --- | --- |
| **Variable** | **OR** **[95%CI]** | ***p*-value** | **AIC** |
| **Age** **class,** **by** **sex** |  |  | 111.35 |
| Baseline: Male adult (+1A male) | Baseline |  |  |
| Female adult (+1A female) | 3.43 [0.91-13.0] | 0.0698 |  |
| Young (1A) | 9.7 [1.2-77.9] | 0.0329 |  |
| **Tick** **infestation** **level** |  |  | 117.69 |
| Baseline: 1-5 ticks | Baseline |  |  |
| 6-10 ticks | 1.64 [0.46-5.8] | 0.4429 |  |
| 11 ticks or more | 3.05 [0.93-10.0] | 0.0668 |  |
| **Species** |  |  | 118.03 |
| Baseline: Song thrushes | Baseline |  |  |
| Blackbirds | 0.58 [0.22-1.5] | 0.2547 |  |
| **Sampling** **year** |  |  | 119.26 |
| Baseline: Year 2023 | Baseline |  |  |
| Year 2024 | 0.85 [0.34-2.1] | 0.7309 |  |

Note: Young (1A) category includes all animals of one-year old, regardless their sex status.

**Supplementary** **references**

Garnier, R., Ramos, R., Sanz‐Aguilar, A., Poisbleau, M., Weimerskirch, H., Burthe, S., Tornos, J., Boulinier, T., 2017. Interpreting ELISA analyses from wild animal samples: Some recurrent issues and solutions. Functional Ecology 31, 2255–2262. https://doi.org/10.1111/1365-2435.12942
